# Adhesion GPCR Gpr133/Adgrd1 regulates volume control and coordination *in vivo*

**DOI:** 10.64898/2026.11.30.770185

**Authors:** Jennifer Bagwell, Brennen Kosmeh, Yufei Wu, James Norman, Nina Auerbach, Albert M. Ricken, Caroline Wilde, Tomás Suchý, Kathrin Landgraf, Kelly R. Monk, Pieter Derksen, Susan Wopat, Ines Liebscher, Michel Bagnat

**Affiliations:** Department of Biochemistry and Cell Biology, Duke University Medical Center, Durham, NC 27710, USA; Rudolf Schönheimer Institute of Biochemistry, Medical Faculty, University of Leipzig, Leipzig, Germany; Washington University in St. Louis School of Medicine, St. Louis, MO, USA; Institute of Anatomy, Medical Faculty, Leipzig University, Leipzig, Germany; University Hospital for Children and Adolescents, Center for Pediatric Research Leipzig (CPL), Medical Faculty, University of Leipzig, Leipzig, Germany; Vollum Institute, Oregon Health & Science University, Portland, OR, USA; Department of Physics, University of California, Santa Barbara, Santa Barbara, California 93106, USA; Center for Biotechnology and Biomedicine, Department of Translational Drug Research and Signal Transduction, University of Leipzig, 04103 Leipzig, Germany

## Abstract

Volume regulation mediated by ion transport is essential for organismal development and physiology. While much has been learned from *in vitro* studies, little is known about cell volume regulation *in vivo*. Here, we show that the adhesion GPCR Gpr133 (also known as Adgrd1) functions in notochord volume control in zebrafish, which is crucial for antero-posterior (AP) axis morphogenesis. Using quantitative live imaging and genetic, optogenetic, and pharmacological perturbations, we find that Ca^2+^ and Gpr133-dependent cAMP act synergistically to regulate chloride channels controlling notochord vacuolated cell volume. Loss of Gpr133 impairs both volume control and its coordination between neighboring cells, causing AP axis defects. Quantitative biophysical modeling results suggest that strong local negative feedback by Ca^2+^ and cAMP is sufficient to regulate volume and achieve volume coordination. Our results uncover an integrated volume control mechanism and reveal the existence of volume coordination between cells as an emergent property of the system.

**Graphical abstract:** 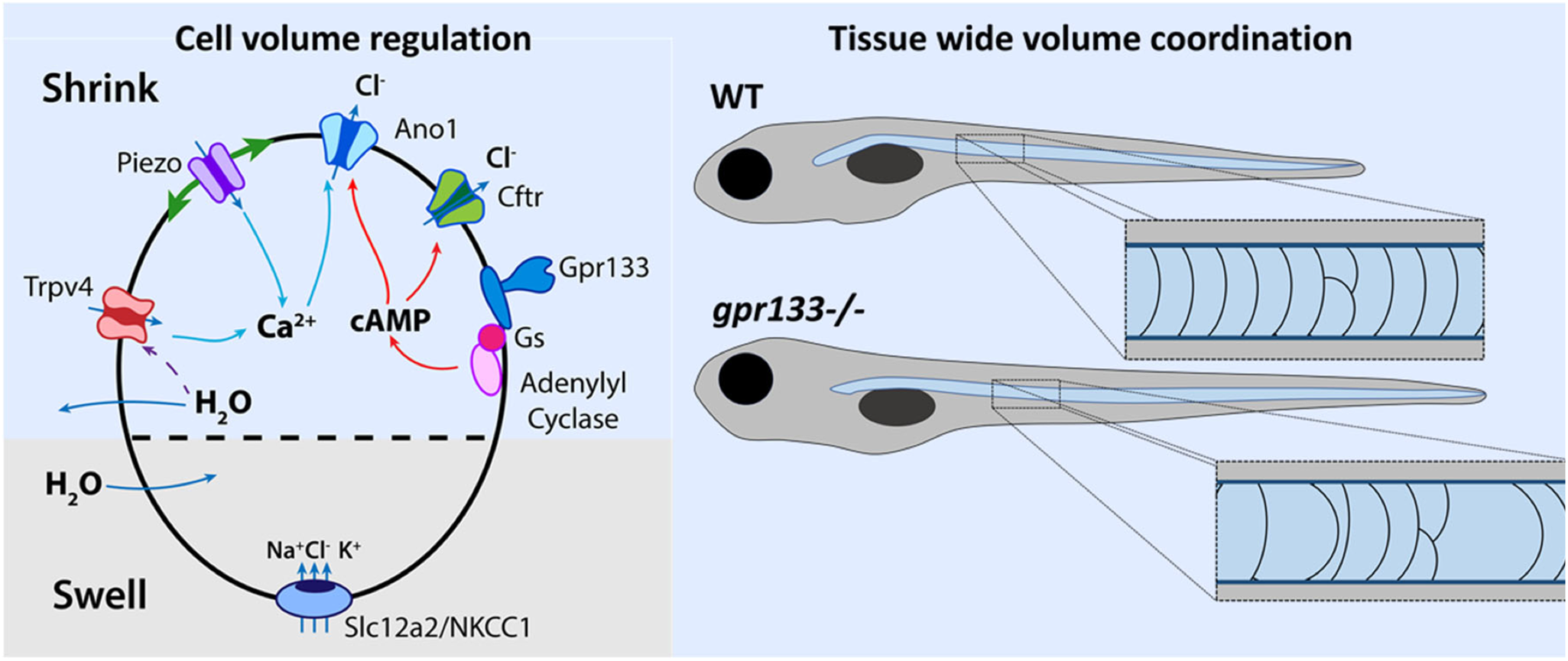

## Introduction

Development of properly proportioned bodies in multicellular organisms requires both volume regulation at the single cell level and coordination between neighboring cells across organs and systems^1^. Although many ion channels regulating cell volume have been identified in cells in culture, little is known about their *in vivo* regulation under physiological conditions and how cell volume control is coordinated across whole tissues within organisms.

At the most basic level, cell volume is regulated by the interplay of osmotic and hydraulic pressure^2,3^. Osmotic pressure is a function of the concentration of solutes in and outside cells and is typically orders of magnitude higher than the hydraulic pressure^4,5^. However, the pressure differential for both factors is of the same order of magnitude, making both changes in osmotic conditions and the mechanical status of the system key variables controlling cell volume^3,5^. In animal cells, osmotic balance has been conceptualized by the classical “pump and leak” model^6^ and many subsequent theoretical and physiological studies have incorporated transport activities for salt ions and small organic molecules, as well as the presence of impermeant ions within cells into sophisticated models^7–10^. Yet how solute transport activities are cross-regulated to achieve volume control and how those activities may be coordinated amongst cells has been difficult to unravel.

One tissue in which the coordinated regulation of cell volume is critically important is the notochord, which supports the embryonic axis and in vertebrates also serves as the scaffold for the spine^11^. In vertebrates, the notochord possesses a core of large (∼50 μm) and highly conserved vacuolated cells^12,13^. In mammals, these cells are found in the nucleus pulposus (NP) at the center of the intervertebral disc (IVD)^14–16^. Each cell harbors one giant fluid filled vacuole^12^ that occupies ∼95% of the cell volume and defines the mechanical properties of the notochord^12,17,18^. Work in zebrafish, where the notochord can be quantitatively imaged *in toto* under intact conditions, has shown that these vacuoles are lysosome-related organelles required for embryonic axis elongation and spine formation^12,17^. Remarkably, during embryogenesis, vacuolated cells reach a typical size and arrange in a pattern that is ruled by a simple packing principle that can be quantitatively reproduced with hydrogels and tubes^19,20^. Genetic manipulation of vacuolated cell numbers, or mechanically induced cell collapse and repair alter the arrangement and volume of the vacuolated cells to fill the available space^13,19^. Furthermore, during spine formation, vacuolated cells adjust their volume and arrangement to locally absorb the compressive force of vertebral bone growth at each vertebra^17^. These processes suggest that vacuolated cell size is sensitive to feedback from its environment. However, the mechanisms that relay information about the size and growth of the whole tissue as the organism develops have not been elucidated.

Adhesion G-protein-coupled receptors (aGPCRs) have emerged as regulators of complex cell and tissue functions including development, cell migration, and immune defense^21–23^. They have also been proposed to act as mechanosensors relaying cues from the cellular environment into intracellular signaling pathways^24,25^. Structurally, aGPCRs consist of a large extracellular N-terminus containing multiple functional domains, a canonical seven-transmembrane domain (TMD), and an intracellular C-terminus that varies in length. The extracellular region can mediate adhesion to neighboring cells or the surrounding matrix, providing an anchor through which mechanical forces may be transmitted to the receptor. These forces, and/or cleavage at the GPCR proteolysis site (GPS), may promote exposure of the *Stachel* sequence, an internal agonist that activates the 7 TMD.

Here, we investigated the function of the mechanosensitive Gs-coupled aGPCR Gpr133/Adgrd1 in zebrafish. We found that zebrafish deficient for Gpr133 have altered notochord vacuolated cell size, body length, and spine defects. Quantitative live imaging revealed that upon loss of Gpr133 function, vacuolated cells display unregulated and uncoordinated volume growth. Using genetic, physiological, and optogenetic perturbations we show that the synergy between Gpr133-dependent cAMP and cytoplasmic Ca^2+^ elevation, mediated in part by Trpv4, modulates the activity of chloride channels CFTR and Ca^2+^-activated Ano1 to control cell volume. Furthermore, theoretical simulations suggest that robust local negative feedback provided by these signals is sufficient to achieve cell-cell volume coordination. Together, our findings reveal Gpr133 as a key regulator of cell volume and suggest a role for mechanical cues in coordinated cell volume regulation and coordination across a whole organ.

## Results

### Gpr133 is required for volume regulation and coordination in notochord vacuolated cells

Gpr133 is an aGPCR that has been shown to function in a mechanosensitive fashion. It regulates glioblastoma growth and osteogenesis in a PTK7-stretch-dependent manner^26–28^, controls oviductal fluid flow via interaction with Plxdc2^29^, and skeletal muscle contractility in response to 5 *α*-dihydrotestosterone^30^. In humans, it has been associated with height^31^, cardiac function regulation^32^ and cancer^26,33,34^, underscoring potential critical physiological role for GPR133. To investigate its *in vivo* function, we used TALENs^35,36^ to generate *gpr133^stl302^*, a mutant with a premature stop codon in exon 3. Comparison of wild-type (WT) and mutant siblings revealed that mutants show significantly increased body length in the 2-14 days post-fertilization (dpf) period and significantly shorter body length in older animals including individuals with severe reduction of antero-posterior (AP) axis length (Fig. 1A-C). This dramatic shift was accompanied by shortening and kinking of the spine axis in adult animals, readily visualized in alizarin red (AR)-stained skeletal preparations, which showed vertebral fusions and clefts in *gpr133* mutants (SFig.1A). Because vertebral patterning in fish is dictated by a segmented blueprint in the notochord sheath^37^ we next examined the expression of segmentation markers *col9a2:GFP-CaaX* and *entpd5-pKred*^13,37^. We found that in *gpr133* mutants the expression of the mineralizing domain *entpd5* is altered in a manner consistent with the observed vertebral defects (SFig.1B).

**Figure 1.**
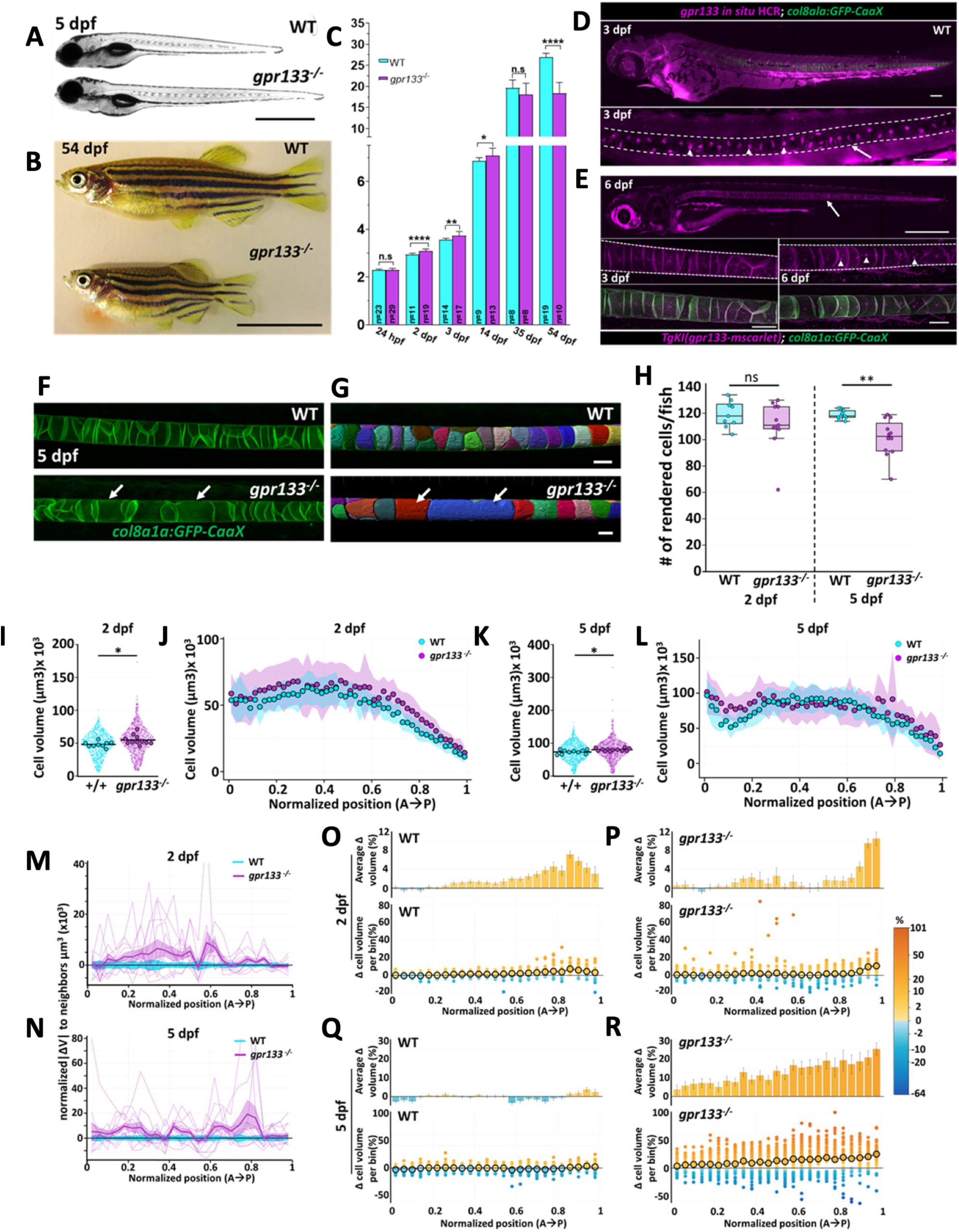
Gpr133 is required for volume regulation in notochord vacuolated cells. A, **B)** Brightfield images of WT (top) and *gpr133* mutant (bottom) at 5 dpf (A) and 54 dpf (B). The adult mutant represent a severely affected individual. Scale bars = 1 mm and 1 cm, respectively. **C)** Average standard length (SL) of WT (cyan) and *gpr133* mutants (magenta). Welch’s t-test. P-value 24 hpf= 0.5056. p-value 2 dpf <0.0001. p-value 3 dpf=0.0013. p-value 14 dpf= 0.0427. p-Value 35 dpf=0.1952. p-value 54 dpf <0.0001. **D)** Whole mount max intensity projection confocal image of *gpr133* HCR at 3 dpf (top). Optical slice of *gpr133* HCR at 3 dpf. Arrowheads point to nuclei, arrow points to notochord, marked by dashed white line. Scale bars are 100 μm. **E)** Top: Whole mount max intensity projection confocal image of a 6 dpf *TgKI(gpr133-scarlet)* larva. Scale bar is 500 μm. Bottom: zoomed max intensity projection images of *gpr133-scarlet*; *col8a1a:GFP-CaaX* expressing larvae at 3 and 6 dpf, respectively. Arrow points to the notochord, arrowheads point to Gpr133 puncta in vacuolated cells. Scale bar is 100 μm. **F)** Confocal images of a Z slice through 5 dpf WT (top) and *gpr133^−/−^* (bottom) expressing *col8a1a:GFP-CaaX* larvae. Arrows mark large vacuolated cells. Scale bar is 50 μm. **G)** 3D reconstruction of (F). Colors are randomly assigned. Scale bar is 100 µm. Arrows point to large vacuolated cells. **H)** Plot of rendered vacuolated cell number at 2 dpf and 5 dpf in WT and *gpr133^−/−^. p*-value= 0.0067, Welch’s t-test. **I)** Distribution plot of vacuolated cell sizes at 2 dpf in WT and *gpr133^−/−^*. *p* =0.023, Welch’s t-test. The large dots indicate the mean of each fish. **J)** Plot of vacuolated cell volume distributions along the AP axis at 2 dpf. WT n= 9, *gpr133^−/−^* n=11 fish. **K)** Distribution plot of vacuolated cell sizes at 5 dpf in WT and *gpr133^−/−^*. *p* =0.012, Welch’s t-test. The large dots indicate the mean of each fish. **L)** Plot of volume distributions along the AP axis at 5 dpf. WT n=10, *gpr133^−/−^* n=12 fish. **M, N)** Plots of cell volume coordination between neighbors along the AP axis at 2 dpf (M) and 5 dpf (N) for WT and *gpr133^−/−^*. n values are as in (J) and (K), respectively. Thick lines are averages of all individuals. Individual tracks are traced with fine lines. Shaded regions indicate standard deviation from the mean. \**p*=0.020 (M), \**p*=0.039 (N), Welch’s t-test. **O-R)** Bar graph (top) and scatter plot (bottom) illustrating the average change in volume per bin (top) and the cell volume change distributions (bottom) in WT (O) and *gpr133^−/−^* (P) over the course of 4 hours at 2dpf (O, P) and 5 dpf (Q, R). n=9, 11, 10, 12 fish, respectively.

To investigate the origin of the axis elongation and vertebral defects, we next used hybridization chain reaction (HCR)^38^ to determine the expression pattern of *gpr133*. Confocal imaging revealed robust expression in vacuolated cells of the notochord, as well as in heart and brain tissue at 5 dpf (Fig.1D). Close examination revealed localization of the transcript in the nuclei of vacuolated cells (Fig.1D, arrowheads), a feature associated with long-lived transcripts^39^. To determine the subcellular localization of Gpr133 we used an intron-targeting CRISPR/Cas9-based genome editing method^40^ to generate the knock-in fusion transgene *gpr133-mScarlet*. Live confocal imaging revealed robust expression of Gpr133-mScarlet in the plasma membrane notochord vacuolated cells, as well as a small pool of intracellular puncta (Fig1.E), likely endosomes, that is consistent with the typical pattern of GPCRs^41^.

Previous studies have shown that inflation of vacuolated cells is linked to elongation and stiffening of the AP axis^12,17,18,42,43^ and that loss of vacuolated cells or vacuole fragmentation leads to shortening of the AP axis^13,17,44^. Conversely, increased vacuolated cell size is associated with longer AP axis^45^. Confocal imaging of 6 dpf WT and *gpr133−/−* siblings expressing *col8a1a:GFP-CaaX* to specifically label the plasma membrane of vacuolated cells^13^ revealed the presence of extremely large vacuolated *gpr133* mutants (Fig.1F, G, arrows). Notably, while at 2 dpf cell numbers were not significantly different between WT and *gpr133* mutants, we counted significantly fewer cells in *gpr133* mutants compared to WT at 5 dpf (Fig.1H).

Next, to monitor vacuolated cell dynamics, we developed a quantitative imaging and analysis pipeline to monitor vacuolated cell volume throughout the entire notochord via 3D rendering. Consistent with previous work^17^, the cell volume profile in WT followed a characteristic S-shaped pattern^17^ along the AP axis, with a small variance between animals (Fig.1J, K). At 2 dpf, the average volume of vacuolated cells was significantly higher in mutants compared to WT (Fig.1I). This difference was consistently present along the entire AP axis and with high variance between animals in *gpr133* mutants (Fig.1J). Analysis at 5 dpf revealed that the average cell volume remained significantly larger in *gpr133* mutants compared to WT, including the presence of giant cells larger than 300,000 μm^3^ in volume (Fig.1K). For reference, the average volume of a HeLa cell is ∼3,000 μm^3^ ^46^. Longitudinal live imaging revealed processes of cell fusion (SFig.1C), likely responsible for the generation of the largest cells, as well as areas of vacuolated cell collapse (SFig.1D), a phenomenon likely due to mechanical failure upon loss of plasma membrane reservoirs^13,47,48^. In areas of collapse, we also detected repair, with the formation of new and smaller vacuolated cells (SFig.1E), as reported previously for *cavin1b* mutants^13^. These phenomena account for the reduction in cell numbers detected at 5 dpf in *gpr133* mutants (Fig.1H) and are also likely responsible for the segmentation and vertebral malformations (SFig.1), as similar defects were shown previously to occur upon mechanical injury of the notochord ^49^.

When we analyzed cell volumes profiles along the AP axis at 5 dpf we found that *gpr133* mutants also exhibited areas with larger cells bounded by cells that were smaller than those of WT for the same AP location (Fig.1J, L), suggesting a loss of volume coordination between cells. To measure the level of vacuolated cell volume coordination between neighboring cells we developed a computational routine in which we calculate for each cell the average, absolute volume difference, |ΔV|, with respect to its two adjacent neighbors in both anterior and posterior directions (see Methods). Interestingly, WT animals exhibit relatively low |ΔV| values with a narrow spread, indicative of a high level of volume coordination. By contrast, *gpr133* mutants show significant and large differences, as well as large fluctuations in |ΔV| at both 2 and 5 dpf (Fig.1M, N). These data suggest that Gpr133 function is required to maintain volume coordination between neighboring cells.

Next, we monitored vacuolated cell volume changes over a 4-hour period at 2 and 5 dpf. To facilitate visualization and tracking, we divided the AP axis into 25 bins, which is consistent with the length scale used above for measuring volume coordination. At 2 dpf, both WT and mutant showed increases in volume, particularly in the posterior portion of the notochord (Fig.1O, P), which are consistent with vacuolated cell inflation being restricted to the posterior at that stage^43,50^. At 5 dpf, *gpr133* mutants continued to show volume increases at various AP locations (68% cells increase, 32% cell decrease), with net volume increase (Fig1.R). By contrast, in WT we detected areas of cells with small volume increases and areas with small volume decreases that were balanced overall (48% cells increase, 52% cells decrease), with close to zero net changes in volume for the observed period (Fig.1Q). These data indicate that while WT reached a stationary phase of volume regulation around 5 dpf, in *gpr133* mutants volume increases persisted.

To characterize how differential volume regulation is related to AP axis standard length (SL)^51^, we developed a quantitative analysis pipeline to measure total notochord volume through embryonic and early larval development (Fig.2A). To this end, we segmented the outline of the notochord from the aligned volumetric data^52^ to construct surface meshes^53^, which we used to compute the total notochord volume at each timepoint^54^ (Fig.2B). Plotting volume over time revealed a rapid growth phase that then slowed down as the larvae developed (Fig.2C), in agreement with volume changes in single cells detected in the same developmental window (Fig.1N, Q). We then compared notochord volume with SL and found a near perfect 1:1 correlation (R=0.97) (Fig.2D). Additionally, we measured a modest growth in the notochord radius over embryonic to early larval development (Fig.2E-G). Together, these quantifications indicate that notochord lengthening rather than increases in circumference dominates the increase in total volume (Fig.2E-G). Thus, notochord volume is tightly linked to notochord and AP body axis elongation.

**Figure 2.**
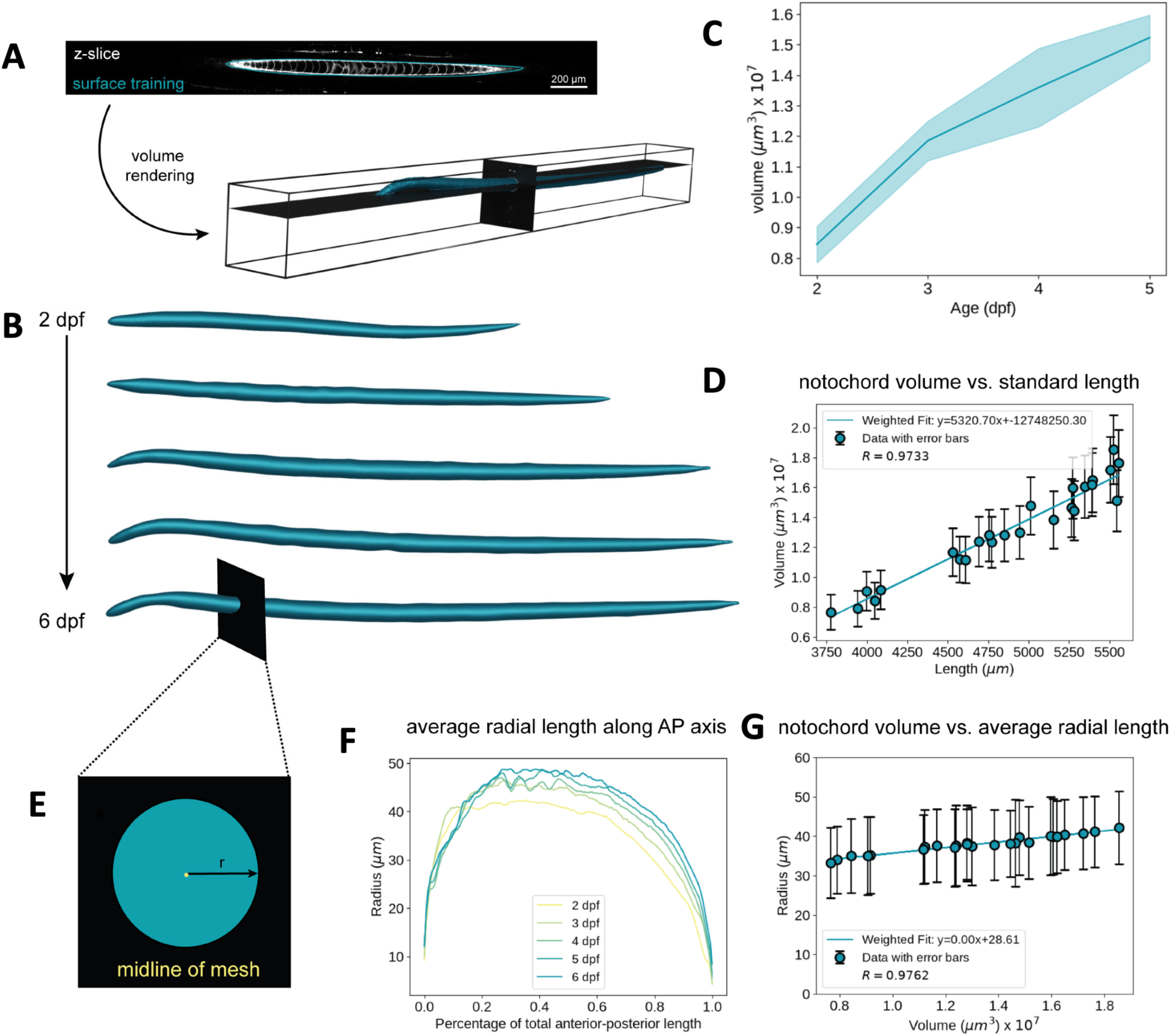
Notochord volume increase drives notochord and AP axis elongation. **A)** Schematic of analysis pipeline used to create 3-dimensional meshes of the notochord from segmentations. **B)** Time series from 2 to 6 dpf of representative notochord meshes used to calculate total notochord volumes. **C)** Plot of notochord volume vs. age from 2 to 5 dpf. Shaded regions indicate standard deviation from the mean. n=5 fish for each age. **D)** Plot of total notochord volume vs. standard length. Solid line represents the weighted linear fit (m = 5320.70 μm^2^, R = 0.9733). **E)** Diagram of radius calculations from notochord mesh renderings. **F)** Graph showing the change in notochord radius over time (2-6 dpf) along the anterior-posterior axis. **G)** Plot of notochord radius vs. volume. Solid line represents the weighted linear fit (m = 0.00 μm^−2^, R = 0.9762).

Together, these data show that loss of Gpr133 function leads to dysregulated expansion of notochord vacuolated cell volume, causing increased AP axis elongation in embryos and early larvae. This is followed by cell collapses that ultimately lead to vertebral defects and axial defects in older animals. Our results also show that in addition to the loss of volume control, loss of Gpr133 also leads to impaired volume coordination between neighboring cells along the whole notochord axis.

### Gpr133 modulates volume regulation via cAMP

Gpr133 has been shown to signal via modulation of the adenylyl cyclase (AC)/cAMP/protein kinase A(PKA) pathway^34,55–57^. To study the effect of volume increase on Gpr133 activity, we first used COS-7 cells and osmotic swelling. We found that upon incubation with hypotonic media (full lines) for 30 min, cAMP production was significantly increased in confluent COS-7 cells transfected with human GPR133 compared to isotonic conditions (dashed lines), indicating that GPR133 activity is sensitive to volume changes (Fig. 3A). Second messenger accumulation already increased after 15 min, which is consistent with the observed increase in COS-7 cell size upon incubation with hypotonic media (SFig.2A). Osmotic swelling activation of GPR133 depended on the presence of a complete cleavable N-terminus, and the internal *Stachel* sequence, as transfection of mutants only exhibiting the 7 TMD, or those lacking the pentraxin domain (GPR133ΔPTX) showed reduced response to swelling, similar to those receptors with disrupted GPS cleavage (GPR133H543R) or *Stachel* (GPR133F547A) sequences, despite all proteins exhibiting comparable surface expression (SFig.2B).

**Figure 3.**
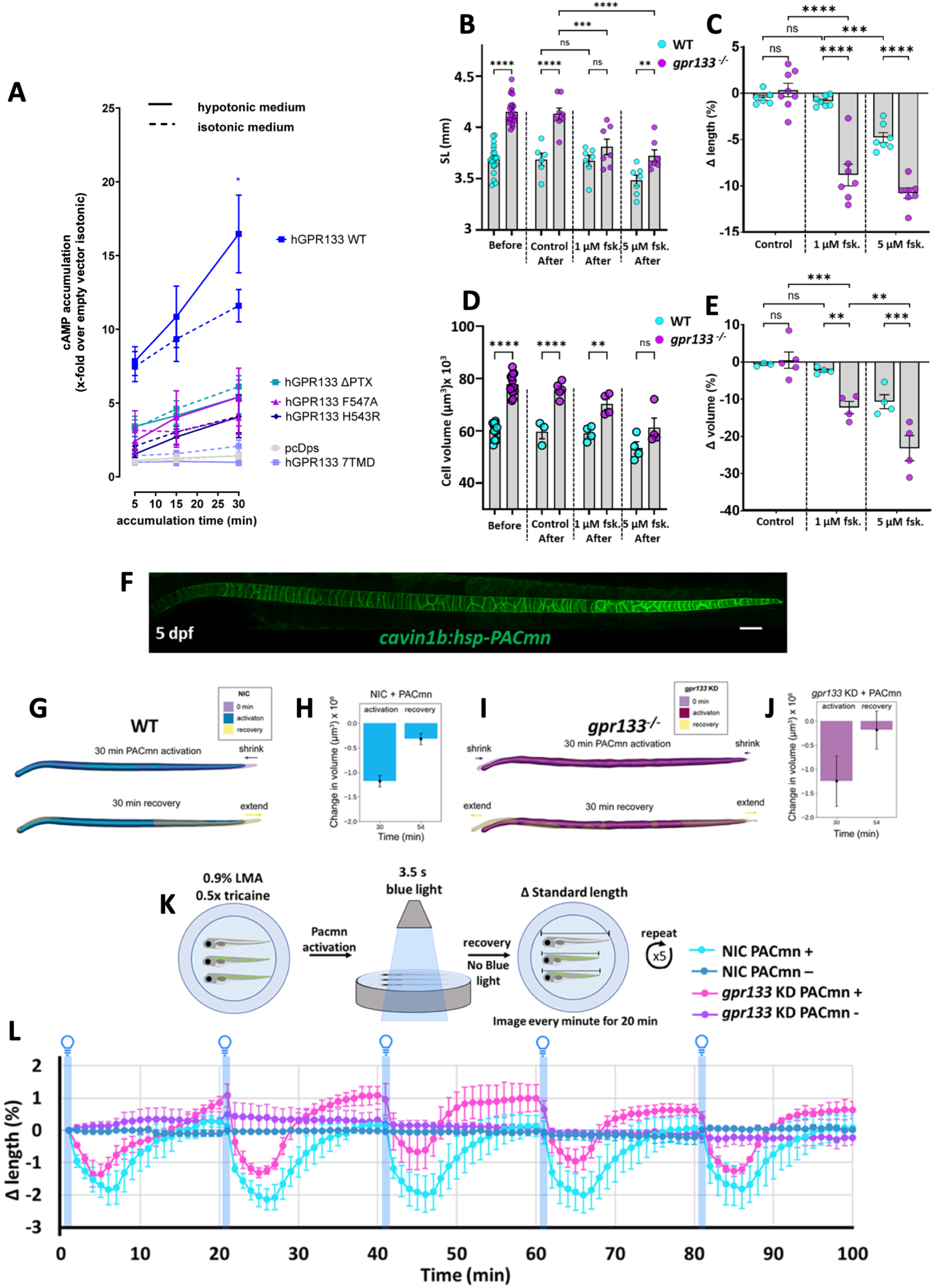
Gpr133 modulates volume regulation via cAMP. **A)** Graph of cAMP levels in COS-7 cells transfected with GPR133 full-length and mutant constructs that were exposed to either hypotonic (solid lines) or isotonic (dashed lines) medium. cAMP levels significantly increase in WT, but not in GPR133 mutant-expressing cells undergoing cell swelling. Statistics were performed using two-way ANOVA with Sidak’s multiple comparison *p < 0.05; **p < 0.01; ***p < 0.001 comparing increase over time and differences between isotonic and hypotonic conditions. **B)** Standard length (SL) of 5 dpf WT (cyan) and *gpr133*^−/−^ (magenta) before and after 2 hours treatment with (DMSO control, 1 µM and 5 µM) forskolin (fsk). ‘Before’ time point includes all individuals for all conditions before treatments. \*\*\*\**p*<0.0001, \**p*=0.0413, \**p*=0.0287, respectively, 2-way ANOVA with Tukey’s multiple comparison test. n=11, 13, 3, 5, 4, 4, 4, 4 fish, respectively. **C)** Change in standard length after 2 hours of forskolin treatment (control, 1 µM and 5 µM fsk.). \*\*\*\**p*<0.0001, \*\**p*= 0.0195, 2-way ANOVA with Tukey’s multiple comparisons test. n=3, 5, 4, 4, 4, 4 fish, respectively. **D)** Graph of average cell volume before and after 2 hours of forskolin treatment (control, 1 μM, and 5 μM). Before time point includes all individuals for all conditions before treatments. \*\*\*\**p*<0.0001 \*\**p*=0.0083, 2-way ANOVA with Tukey’s multiple comparisons test. n values are the same as those reported in panel B. **E)** Graph of % change in average cell volume after 2 hours of forskolin treatment (control, 1 μM and 5 μM forskolin). \*\**p*=0.0033. \*\*\**p*=0.0005. \*\*\**p*=0.0007. \*\**p*=0. 0044, respectively, 2-way ANOVA with Tukey’s multiple comparisons test. n values are the same as those reported in panel (C). For panels B-E error bars indicate S.E.M. **F)** Fluorescent confocal image of a 5 dpf larva expressing *TgKI*(*cavin1b:hsp-PACmn*) in vacuolated cells of the notochord. Scale bar= 100 µm. **G)** Reconstructed mesh from a WT 5 dpf zebrafish before (top) and after (bottom) 30 minutes of PACmn activation (every 6 minutes). Arrows indicate the growth and extension of the reconstructed mesh over 30 minutes. **H)** Plot of total notochord volume change during PACmn activation and recovery in 5 dpf WT larvae. Error bars represent standard deviation from the mean (SD). n=3 fish. **I)** Reconstructed mesh from a *gpr133* KD 5 dpf zebrafish before (top) and after bottom 30 minutes of recovery after PACmn activation. **J)** Plot displaying the change total notochord volume during PACmn activation and recovery in 5 dpf *gpr133* KD larvae. Error bars are SD. n=5 fish. **K)** Schematic of PACmn activation/recovery experimental setup. **L)** Change in standard length of PACmn positive and PACmn negative WT and *gpr133* KD after 3.5-second blue light activation. Blue bars indicate PACmn activation. Activation was followed by a period of recovery where fish were only imaged with white light. Fish were imaged in 1-minute intervals. n=3. PACmn negative fish do not significantly shrink, while PACmn + fish continually shrink during activation window. Gpr133 KD fish overshoot their starting length during the recovery window while NIC fish return to the same initial length. Errors indicate standard deviation from the mean.

Next, we tested if forskolin, an activator of ACs^58^, can rescue *gpr133* mutants. To this end, we treated 5 dpf larvae obtained from *gpr133+/−* in-crosses with 1 or 5 μM forskolin for 2 hours and monitored SL and vacuolated cell volume before and after treatment. Following genotyping, we found that forskolin treatment largely rescued the increased SL and cell volume phenotype of *gpr133* mutants at both concentrations after only 2 hours of treatment (Fig.3B-E). Interestingly, while 5 μM forskolin treatment also reduced SL in WT, only *gpr133* mutants were shrunk by 1 μM forskolin and reduced SL and volume significantly more than WT (Fig.3C, E), indicating that loss of Gpr133 renders the animals more sensitive to low doses of forskolin compared to WT. Remarkably, live imaging revealed that the AP axis can shrink in both WT and *gpr133* mutants upon incubation with forskolin (Sup. video 1). Monitoring vacuolated cell volume dynamics along the AP axis before, during, and after forskolin treatment revealed a consistent effect of 1 μM forskolin along the whole notochord in *gpr133* mutants that was largely reversed upon forskolin washout(SFig.2C, Sup. video 2). At 5 μM forskolin, recovery was relatively slow in *gpr133* mutants compared to WT fish, which showed localized volume changes and a strong recovery response upon washout (SFig.2D, Sup. video 2).

To determine whether the effect of increased cAMP on notochord cell volume and SL is specific to the notochord, we generated a transgenic line, *TgKI(cavin1b:hsp-PACmn)*, expressing the blue light-activated AC PACmn^59^ specifically in notochord vacuolated cells (Fig.3F). To do this, we used CRISPR/cas9 mediated knock-in to insert PACmn upstream of the *cavin1b* promoter as shown previously^60^. To test the effect of PACmn activation in vacuolated cells, we first used a regime of activation with blue light (488 nm) followed by 3D imaging on a confocal microscope (568 nm) every 6 minutes. To facilitate imaging experiments with different transgenes, we used a well-established CRISPR-based F0 transient knockdown (KD) approach^61,62^ to target *gpr133*, which closely phenocopies *gpr133−/−* mutants (S.Fig.6C). We found that upon PACmn activation, the AP axis of PACmn-expressing larvae shrank compared to controls in both 5 dpf WT and *gpr133* KD larvae (Sup. video 3). Monitoring notochord volumetry, as described in Figure 2, after five cycles of blue light exposure revealed that activation of PACmn reduced both the length (Fig.3G, I, top) and total volume of the notochord by 7.4% and 7.7% for non-injected controls (NIC) and *gpr133* KD, respectively (Fig.3H, J). This effect could be reversed upon recovery without blue light for 30 minutes (Fig.3G-I, bottom, and Sup. Video 3).

Next, we used a wide field illumination and recovery setup (Fig.3K) to carry out repeated cycles of PACmn activation and recovery with continuous monitoring of SL. We found that repeated cycles of activation and recovery led to alternating shrinking and recovery of SL in PACmn-expressing 5 dpf NIC and *gpr133* KD larvae (Fig.3L, and Sup. video 4). Consistent with the volume measurements, while NIC larvae recovered the initial SL, *gpr133* KD larvae consistently surpassed the initial SL value during recovery in the dark. We also observed a clear attenuation of the response after the third cycle.

Together, these data show that Gpr133 regulates AP axis length via cAMP production to regulate vacuolated cell and organ volume in the notochord.

### Slc12a2 functions in vacuolated cell volume increase

Changes in cell volume occur when differences in solute content across the plasma membrane due to the activity of channels and transporters generate osmotic gradients that drive passive water flow^4,63^. To identify candidate effectors of volume regulation, we searched publicly available gene expression data^64,65^, datasets comprising RNA sequencing of isolated pig nucleus pulposus (NP) cells (GSE346529), and phospho-proteomics of pig NP cells (Sup. Table 1). We found that, consistent with published in situ hybridization data^66^, *slc12a2* (a.k.a., NKCC1) is highly expressed in vacuolated cells. Slc12a2 is Na^+^/2Cl^−^/K^+^ electroneutral cotransporter and one of the major mediators of Na^+^, Cl^−^ and K^+^ influx into animal cells, and has been implicated in cell volume regulation *in vitro*^2,63^. Interestingly, our phospho-proteomics data from NP cells showed that Slc12a2 is phosphorylated at multiple residues, which have been shown to be activating modifications^67^. We therefore tested whether Slc12a2 activity is required for cell volume regulation in vacuolated cells using our CRISPR-based KD approach (S.Fig.6A).

KD of *slc12a2* in WT led to a significant reduction in SL at 3 dpf compared to non-injected controls (NIC) (Fig.4A, B). We then performed 3D imaging to measure vacuolated cell volume and found a significant reduction in average cell volume (Fig.4C) that was apparent in the anterior half of the AP axis in *slc12a2* KD larvae compared to NIC (Fig.4D), suggesting Slc12a2 activity is required for vacuolated cell inflation. At 5 dpf, when AP axis elongation is temporarily paused, KD of *slc12a2* in WT did not have the same effect as seen at 3 dpf (Fig.4E/I). Then, we performed a KD experiment in embryos obtained from *gpr133+/−* in-crosses and measured SL, and vacuolated cell volume at 5 dpf. Both increases in SL (Fig.4F/G) and average vacuolated cell volume (Fig.4H) in *gpr133−/−* mutants were partially rescued upon *slc12a2* KD. Interestingly, we found a significant reduction in vacuolated cell volume in double *gpr133−/−*;*slc12a2* KD animals compared to *gpr133−/−; slc12a2* NIC along the whole AP axis that was accompanied by a reduction in variance between animals (Fig.4J), suggesting that the increased cell volume is due to the uncompensated activity of Slc12a2.

**Figure. 4.**
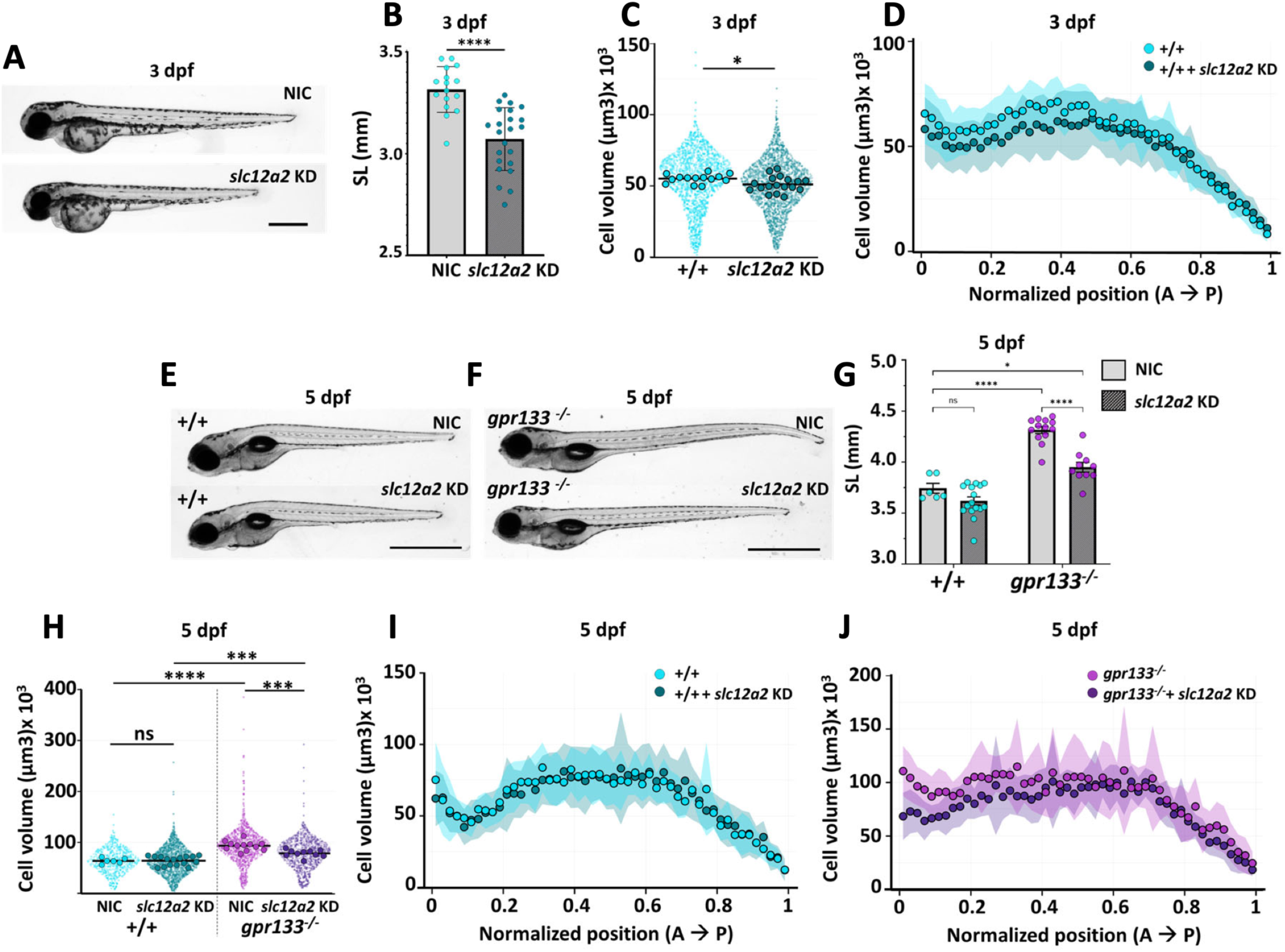
Slc12a2 functions in vacuolated cell volume increase. **A)** Whole mount bright field image of 3 dpf WT (top) and *slc12a2* KD (bottom) zebrafish larvae. scale bar=500 µm**. B)** Plot of standard length (SL) () in non-injected control (NIC) and *slc12a2* KD larvae, *p*<0.0001, n=16 and n=23, respectively. Standard t-test with Welch’s correction. Error bars indicate standard error from the mean (SEM). **C)** Plot of vacuolated cell volume distributions in 3 dpf WT (n=14) and *slc12a2* KD (n=18) larvae. Larger points indicate average volume per fish. *p*=0.0138, Welch’s t-test**. D)** Plot of vacuolated cell volume distributions along the AP axis in WT (n=14) and *slc12a2* KD (n=18) at 3 dpf. Shaded area indicates SEM **E)** Whole mount bright field image of 5 dpf WT (top) and *slc12a2* KD larvae (bottom). scale bar=1 mm. **F)** Whole mount bright field image of a 5 dpf *gpr133^−/−^* larva (top) and *gpr133^−/−^* injected with *slc12a2* KD. scale bar=1mm. **G)** Plot of standard length (SL) at 5 dpf. n=6,16,13,10 fish, respectively. **** *p*<0.0001, \**p*= 0.0376, 2-way ANOVA with Tukey’s multiple comparison test. **H)** Violin plot displaying vacuolated cell volumes in WT and *gpr133^−/−^* with and without *slc12a2* KD. n values are the same as panel (G). \*\*\*\**p*<0.0001, \*\*\**p*=0.00032, *p*=0.00029 respectively. 2-Way ANOVA with Holm-adjusted pairwise t-tests. Larger points indicate average volume per fish. **I)** Plot of vacuolated cell volume distributions along the AP axis for 5 dpf WT and WT + *slc12a2* KD. WT n=6, *slc12a2* KD*^−^* n=16. **J)** Plot of vacuolated cell volume distributions along the AP axis for 5 dpf *gpr133−/−* and *gpr133−/−* + *slc12a2* KD. *gpr133−/−* n=12, *slc12a2* KD*^−^* n=10. Shaded regions indicate standard deviation from the mean.

Together, these data reveal that *slc12a2* plays a role in vacuolated cell expansion and AP axis elongation and that its activity accounts for at least part of the vacuolated cell volume increase that occurs in *gpr133* mutants.

### Gpr133-dependent cAMP and cytoplasmic Ca^2+^ elevation synergize to regulate vacuolated cell volume

Cytoplasmic Ca^2+^ elevation mediated by Trpv4 and Piezo 1 channels is known to occur upon hypotonic shock and has been implicated in cell volume regulation in cell culture and in red blood cells^68–78^. We reasoned that such a response might be evoked by the volume increase present in *gpr133* mutants, possibly rendering the mutants more sensitive to forskolin (Fig.5A). To test this possibility, we first treated 5 dpf WT larvae with 1 μM forskolin, or with 10 μM EACT, a specific Trpv4 activator^79^ that we validated in zebrafish (SFig.3), or with both compounds combined. We found that while either treatment alone did not have a significant effect at those concentrations, when combined, both SL and vacuolated cell volume were significantly reduced compared to controls treated with vehicle (Fig. 5B, C). This suggests synergistic or co-dependent effects of both intracellular signals. In *gpr133* mutants forskolin treatment alone is sufficient to reduce SL and vacuolated cell volume, suggesting that under these conditions Ca^2+^ levels are already high enough to not require further stimulation. Ratiometric imaging of cytoplasmically expressed Ca^2+^ indicator GCAMP6f^80^ and mCherry revealed significantly elevated Ca^2+^ levels in vacuolated cells of *gpr133* mutants compared to WT siblings (Fig.5D). These data show that *in vivo* cAMP and Ca^2+^ synergize to regulate vacuolated cell volume.

**Figure 5.**
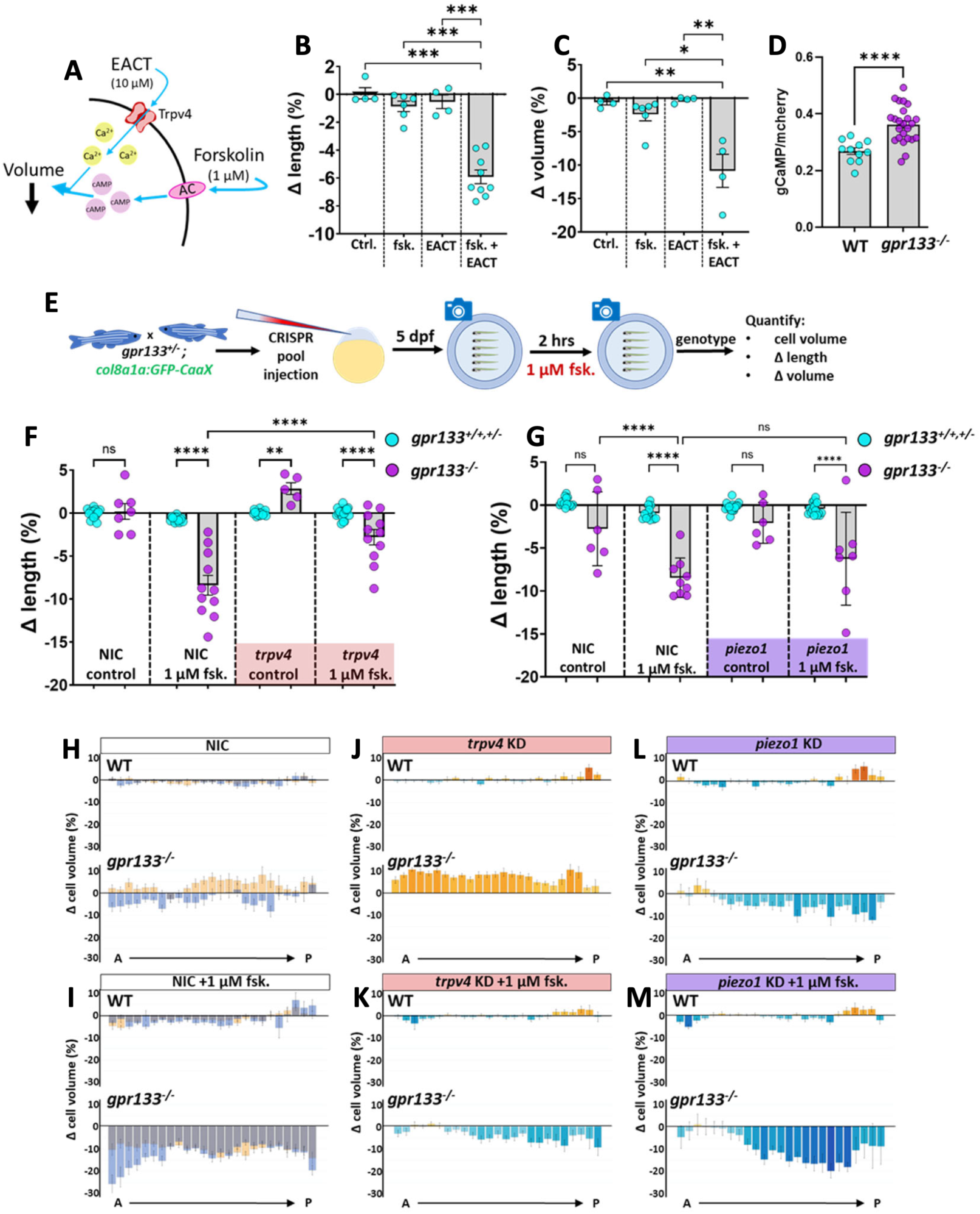
cAMP and Ca^2+^ synergy mediates volume decrease in vacuolated cells. **A)** Cartoon depicting pharmacologically induced Ca^2+^ and cAMP accumulation leading to cell volume decrease. **B)** Plot of percent change in standard-length of 5 dpf larvae treated with vehicle control (n=4), 1 µM fsk (n=6), 10 µM EACT (n=4), and 1 µM forskolin + 10 µM EACT (n=9). \*\*\**p*=0.0003. \*\*\**p*=0.0004. \*\*\**p*=0.0009, respectively, 2-way ANOVA with Tukey’s multiple comparisons test. **C)** Plot of average percent change of vacuolated cell volume in 5 dpf larvae treated with vehicle control, 1 µM forskolin, 10 µM EACT, and 1 µM forskolin + 10 µM EACT. n values are the same as reported in panel B. \*\**p*=0.0050, \**p*=0.0263, \*\**p*=0.0041, 2way ANOVA with Tukey’s multiple comparisons test**. D)** Plot of the ratio of gCaMP6f integrated fluorescence density over mCherry integrated density for WT (n=11) and *gpr133^−/−^*(n=24) in the notochord at 5 dpf. \*\*\*\**p*<0.0001, Welch’s t-test. **E)** Schematic illustrating the experimental procedures for channel KD and forskolin treatment experiments. *gpr133^+/−^*;*col8a1a:GFP-CaaX* were in-crossed and injected with gRNA/CRISPR pools targeting *trpv4* or *piezo1* at the one cell stage. At 5 dpf, larvae were imaged for SL, and volume analysis. After initial imaging, 1 µM forskolin was added for 2 hours. Imaging was repeated after 2 hours and analyzed for SL and volume. All animals were collected and genotyped. **F)** Plot showing the percent change in SL of 5 dpf WT and *gpr133−/−* with and without *trpv4* KD larvae treated with vehicle control or 1 µM fsk. n=15, 7, 13, 11, 18, 5, 18, 11, respectively. \*\**p*=0.0023, \*\*\*\**p*<0.0001, 2-way ANOVA with Tukey’s multiple comparisons test. **G)** Plot of percent SL change of 5 dpf larvae treated with vehicle control or 1 µM forskolin in WT and *gpr133−/−* with and without *piezo1* KD. n=14, 6,13, 9, 17, 6, 16, 7 fish, respectively. \*\*\*\**p*<0.0001, 2-way ANOVA with Tukey’s multiple comparisons test. **H-M)** Plots of average change in volume for WT(top) and *gpr133^−/−^* (bottom) over 2 hours in control conditions (H, J, L) and 1 µM forskolin treated (I, K, M) along the anterior-posterior axis divided in 25 bins as in Fig.1. Control values from all *trpv4 and piezo1* KD experiments were combined for NIC conditions. n values for (H) 11, 10; (I) 9, 16; (J) 6, 5; (K) 6, 10; (L) 4, 4; (M) 3, 6 fish, respectively.

Published gene expression data indicate that *trpv4* and *piezo1*, are expressed in the notochord^81,82^. To test their role in vacuolated cells, we used our F0 CRISPR/Cas9 KD approach (S.Fig.6A) and found that while KD of either channel produced some cells that were much larger than in NIC, it did not affect significantly the average vacuolated cell volume (Sup.Fig.4A, F) but seemed to increase cell volume variability across the AP axis (Sup.Fig.4B, G). On the other hand, KD of *piezo1* but not *trpv4* compounded the increase in vacuolated cell volume in *gpr133* mutants (SFig.4C, H), suggesting that *piezo1* functions in volume regulation independent of Gpr133. We then examined if volume coordination was affected using the analysis described in Figure 1M, N. Interestingly, KD of Trpv4 or Piezo1 led to a sharp and significant loss of volume coordination along the AP axis compared to NIC (SFig4.D, I) that was independent of *gpr133* for *piezo1* but not for *trpv4* (SFig4.E, J).

Next, we tested if the increased sensitivity of *gpr133* mutants to low doses of forskolin is linked to Trpv4 or Piezo1 activity. To this end, we performed a KD experiment in embryos obtained from *gpr133+/−* in-crosses and then treated 5 dpf larvae with 1 μM forskolin, recorded the effect on SL and vacuolated cell volume, and then genotyped all animals (Fig.5E). After measuring SL changes, we found that, consistent with the data shown above (Fig.4), *gpr133−/−* but not WT are sensitive to 1 μM forskolin. We also found that KD of *trpv4* (Fig.5F) but not of *piezo1* (Fig.5G) significantly reduced the response to 1 μM forskolin in *gpr133* mutants. This response was also apparent when monitoring changes in vacuolated cell volume along the AP axis before and 2 hours after incubating larvae with vehicle or 1 μM forskolin. In control conditions, NIC *gpr133* mutants exhibited volume fluctuations (Fig.5H) that were shifted to net volume increases along the AP axis upon *trpv4* KD (Fig.5J), and to volume decreases upon *piezo1* KD (Fig.5L). By contrast, 1 μM forskolin treatment resulted in volume decreases along the whole AP axis in NIC *gpr133* mutants and in *gpr133*−/−; *piezo1* KD larvae (Fig.5I, M) but were largely abrogated in *gpr133*−/−; *trpv4* KD animals (Fig.5K).

Together, these data show that Trpv4 activity is required for volume coordination and for the increased sensitivity of *gpr133* mutants to low doses of forskolin, suggesting that Trpv4 functions together with Gpr133 to downregulate vacuolated cell volume increases and to promote volume coordination between vacuolated cells. Our data also indicate that Piezo1 likely also functions in volume regulation and coordination independently of Gpr133.

### Ano1 and Cftr, but not Lrrc8 function in Gpr133-dependent vacuolated cell volume regulation

Our data suggest that basal Slc12a2 activity mediates ion influx promoting volume increase in vacuolated cell (Fig.4). Conversely, opening of Cl^−^ channels would cause Cl^−^ efflux and a reduction in cell volume. Cl^−^ channel opening may be mediated via cAMP/PKA activation of Cftr^83,84^, Ca^2+^-dependent activation of Ano1^85,86^, or cell swelling-dependent opening of the volume regulated anion channel Lrrc8 (a.k.a. Swell)^87^, which has been implicated in volume regulation in other systems^87^. However, the role of these channels in cell volume control *in vivo* is unclear. To test the role of Ano1a, Cftr and Lrrc8 in Gpr133-dependent volume regulation, we followed the same paradigm combining F0 KD in *gpr133+/−* in-crosses and forskolin treatment used for investigating the role of Ca^2+^ channels (Fig.5E).

First, we tested the role of each channel under normal conditions. While KD of *ano1* or *lrrc8d* (S.Fig.6A) did not alter average vacuolated cell volumes with respect to NIC, they compounded the effect of Gpr133 loss, producing significantly larger vacuolated cells (SFig.5A, K) and increased variability across the AP axis (SFig.5 B, L, C, M, respectively). By contrast, KD of *cftr* (S.Fig.6B) had no effect (SFig.5F, G, H). We then examined the role of these channels in volume coordination and found that neither KD of *ano1* nor *lrrc8* led to a significant loss of volume coordination between vacuolated cells (SFig.5D, N).

**Figure 6.**
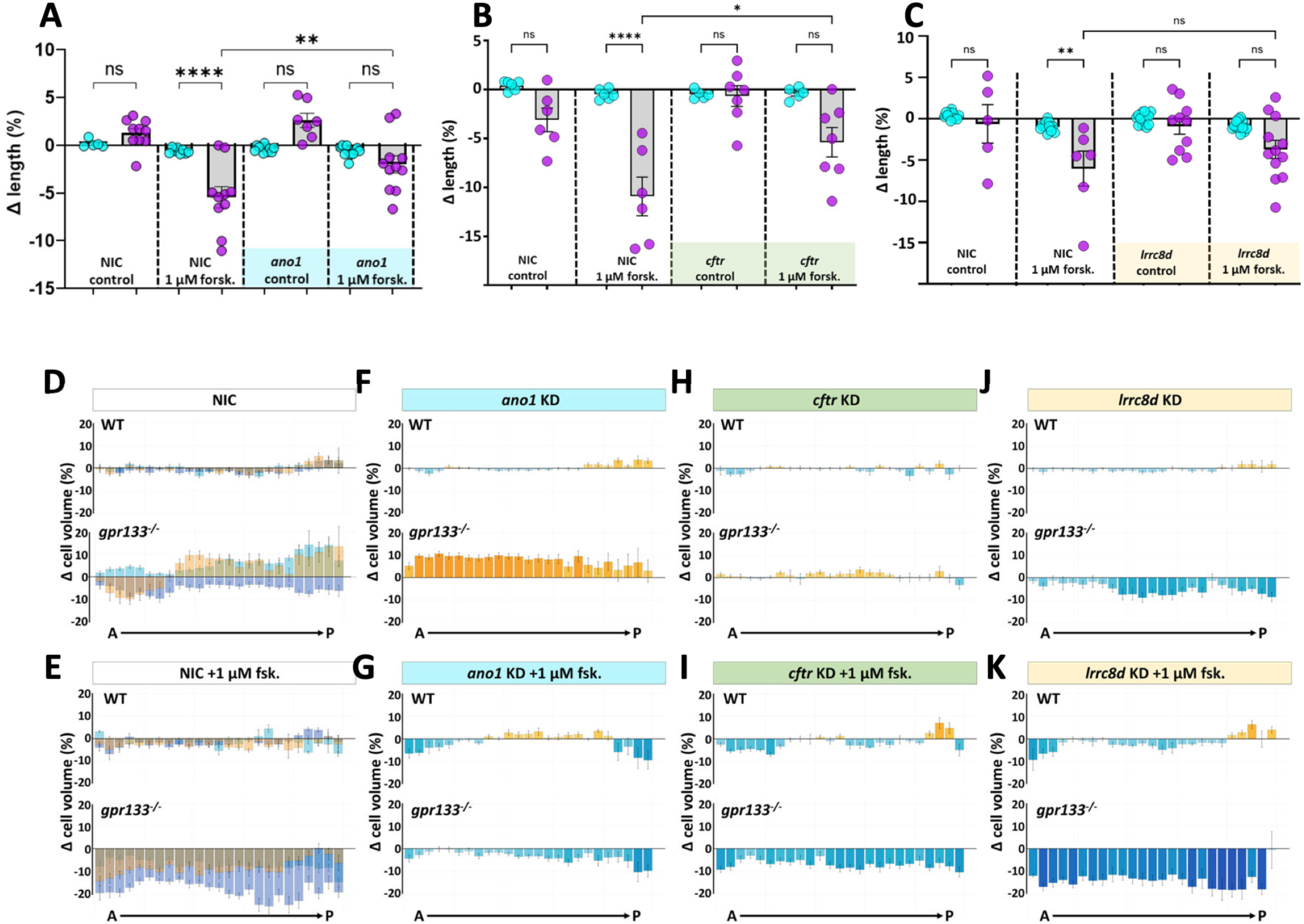
**Chloride channels underlying Gpr133-dependent vacuolated cell volume regulation**. **A-C)** Plots of percent change in length of 5 dpf WT or *gpr133* zebrafish larvae treated with vehicle control or 1 µM fsk with and without *ano1* (A), *cftr* (B)*, or lrrc8d* (C) KD as described in Figure 5. A) n=5, 10, 8, 10, 11, 7, 12, 11, respectively. \*\**p*=0.0032, \*\*\*\**p*<0.0001, 2-way ANOVA with Tukey’s multiple comparisons test. B) n=6, 6, 6, 6, 5, 7, 5, 7 fish, respectively. \*\*\*\**p*<0.0001, \**p*=0.0184, 2-way ANOVA with Tukey’s multiple comparisons test. (C) n=11, 5, 12, 6, 14, 10, 12, 12 fish, respectively. \*\**p*=0.0049, 2-way ANOVA with Tukey’s multiple comparisons test. **D-K)** Plots of average change in volume for WT (top) and *gpr133^−/−^*(bottom) over 2 hours in control conditions (D, F, H, J) and 1 µM forskolin treated (E, G, I, K) along the anterior-posterior axis divided in 25 bins as in Fig.1. n values for (D) 9,19 (E) 6, 21 (F) 5, 7 (G) 3, 10 (H) 2, 6 (I) 1, 7 (J) 4, 5 (K) 1, 5 fish, respectively.

Next, we compared SL before and after treatment with 1 μM forskolin. We found that KD of *ano1* or *cftr*, but not of *lrrc8d*, in *gpr133* mutants significantly reduced the SL decrease triggered by 1 μM forskolin (Fg.6A-C). Consistent with the SL results, vacuolated cell volumes along the AP axis showed a similar behaviour, with an abrogation of the effect of 1 μM forskolin upon KD of *ano1* or *cftr* (Fig.6G, I), but not of *lrrc8d* (Fig.6K).

Together, these data indicate that activation of Cftr and Ano1, but not Lrrc8, is Gpr133-dependent and part of a regulatory volume decrease response in vacuolated cells. Interestingly, loss of Ano1 seems to have effect as Trpv4, suggesting they act together in volume control. Conversely, and consistent with the known activating effect of cAMP^88^, *cftr* exhibits a Gpr133-dependent function in volume control.

### A 1D biophysical model recapitulates notochord cell volume dynamics

To explore how Gpr133 regulates notochord cell volume dynamics, we developed a one-dimensional quantitative model that couples both cell-autonomous (local) and tissue-level (global) mechanical feedback to cell volume sensing and the flux of water and ions. The notochord is represented as a 1D array of *N* = 120 closely packed vacuolated cells, each modeled as a cylindrical compartment with length *L_i_* and fixed radius *R* (Fig. 7A). Cell volume changes arise from transmembrane water flux (*J*_w_) between individual cells and the surrounding interstitial fluid, driven osmotically by transmembrane ion transport. We model the water flux phenomenologically as the sum of four components: (i) a basal flux driven by background ion transport activity, (ii) a local mechanosensitive feedback regulated by membrane tension, (iii) a global feedback determined by the difference between the current total notochord length and a dynamically evolving target length, and (iv) stochastic fluctuations representing noise in ion transport. Membrane tension is assumed to be proportional to the deviation of the cell membrane area from its reference (zero tension) state. Biologically, the local mechanosensitive feedback represents tension sensing mediated by mechanosensitive Ca^2+^ channels as well as by Gpr133-dependent signaling that leads to cAMP production. Cytoplasmic cAMP and Ca^2+^ in turn activate Cl^−^ channels that mediate volume reduction. Global feedback captures tissue level mechanical regulation mediated by Gpr133 that corresponds to periods with notochord and AP axis growth, shrinking, or stability (Fig. 7B). The governing equations for cell length (*L_i_*), the reference cell length (*L_i_*^(0)^), and the target tissue length (*L*_tar_) are:

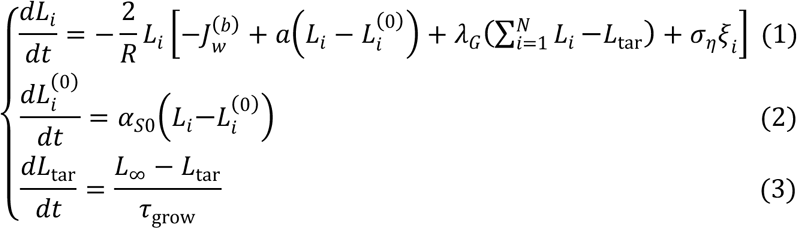

where *J_w_*^(b)^ denotes the basal water influx, *a* characterizes the strength of local mechanical feedback, *λ_G_* is the gain of global volume regulation, *σ_η_* is the noise amplitude, and *ξ_i_*(*t*) is Gaussian white noise. A complete derivation of the model and parameter definitions is provided in the Supplementary Information.

**Figure 7.**
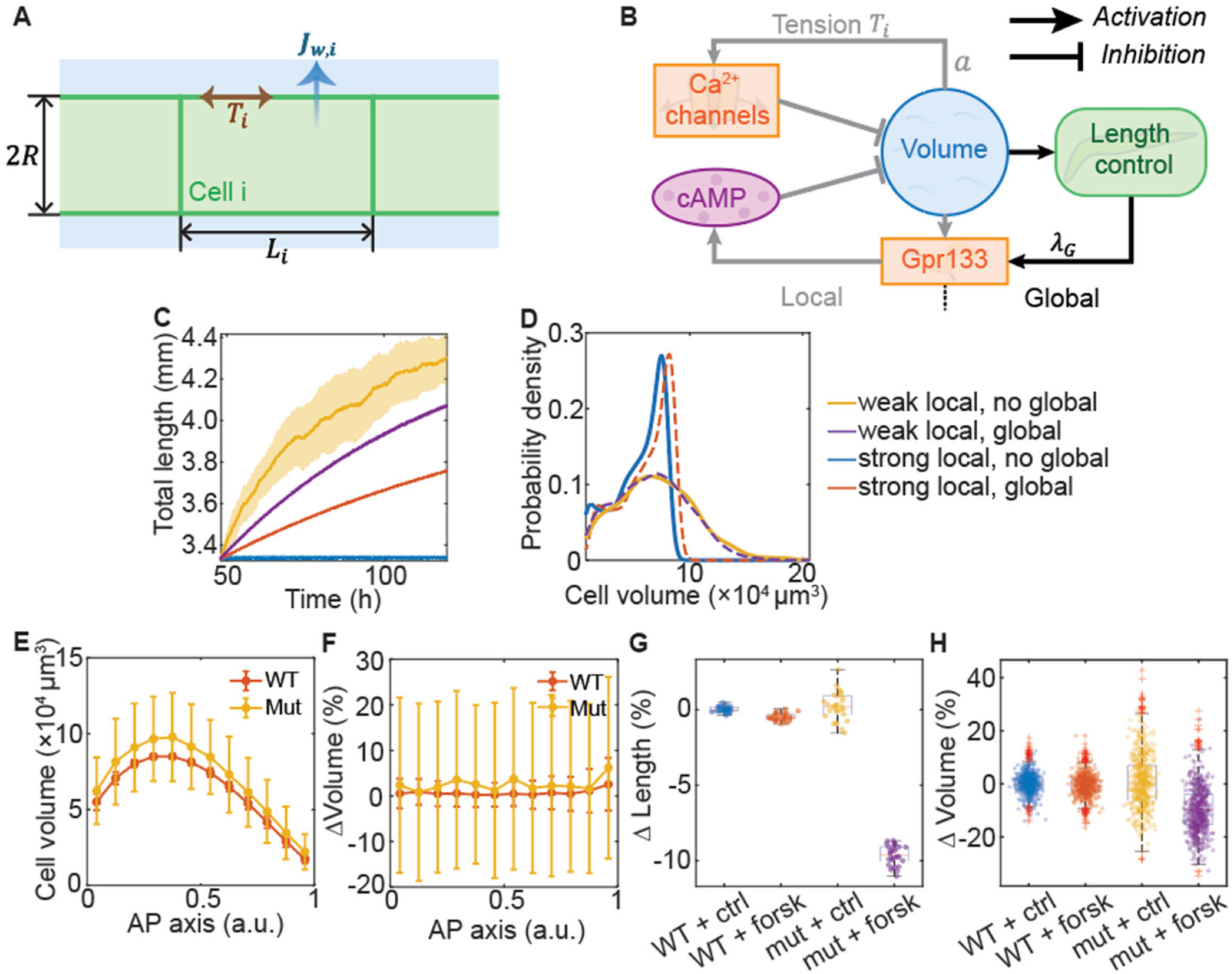
A 1D phenomenological model of Gpr133 mediated cell volume dynamics and coordination through local and global feedback. **A)** Schematic of theoretical model. The zebrafish notochord is represented as a 1D array of *N* = 120 closely packed vacuolated cells immersed in interstitial fluid. Each cell is modeled as a cylindrical compartment with length *L_i_* and fixed radius *R*. Transmembrane water flux (*J*_w_) between each cell and the surrounding interstitial fluid governs cell volume dynamics and is regulated by membrane tension (*T_i_*). **B)** Schematic of the local and global feedback network regulating cell volume dynamics and coordination. **C)** Simulated time evolution of notochord length from 2 to 5 dpf under combinations of strong or weak local feedback and the presence or absence of global feedback. Curves represent the mean of 30 independent simulations, and shaded regions indicate the standard deviation. The yellow line (weak local, no global feedback) reflects the phenotype of *gpr133* mutants. **D)** Distribution of individual notochord cell volumes at 5 dpf under the same four feedback regimes. Panels (C–D) share the same color scheme. **E)** Spatial distribution of notochord cell volume at 5 dpf along the anterior-posterior axis for wild type and *gpr133* mutant tissues. The anterior-posterior axis is divided into 12 bins; bars represent the mean ± standard deviation of all cells within each bin. **(F)** Cell volume change during a 4-hour interval (116 – 120 hpf) along the anterior-posterior axis. Bars represent the mean ± standard deviation within each spatial bin. **(G)** Simulated notochord length change during a 2-hour forskolin treatment in 5 dpf wild-type and *gpr133* mutant tissues. **(H)** Simulated individual cell volume change during the same 2-hour forskolin treatment in wild-type and *gpr133* mutant tissues. Data in (G) and (H) are obtained from 30 independent simulation runs. In the boxplots, crosses indicate observations beyond 1.5 times the interquartile range from the box edges.

To investigate the respective roles of local and global feedback, we simulated four feedback regimes comprising combinations of weak or strong local feedback with the presence or absence of global feedback. These regimes were mapped to the experimental conditions present in WT fish, which exhibit both strong local and global feedback, and in *gpr133* mutants that retain only weak local feedback mediated by mechanosensitive Ca^2+^ channels but lack local cAMP and global feedback. The simulations revealed distinct functions for the two feedback mechanisms. At the tissue level, both local and global feedback reduced fluctuations in total notochord length during growth, with the *gpr133* mutant exhibiting the largest temporal fluctuations (Fig. 7C). Global feedback additionally served a dual role in regulating notochord growth: it promoted tissue expansion when the notochord remained below its target length, while suppressing overgrowth as the tissue approached its final size, consistent with tissue-level mechanical regulation. At the individual cell level, global feedback primarily regulated the overall cell volume but contributed little to reducing cell-to-cell volume variability. In contrast, local feedback primarily reduced the spatial heterogeneity of individual cell volumes (Fig. 7D). Consequently, strong local and global regulation conferred both robust tissue growth and tight coordination of cell volume among cells (Fig. 7E). Remarkably, the model also recapitulated the larger temporal fluctuations in cell volume over a 4-hour period during development observed in *gpr133* mutants (Fig. 7F).

To further examine the robustness of the system, we simulated acute forskolin treatment by increasing the basal water efflux while leaving all feedback parameters unchanged. Under this perturbation, *gpr133* mutants exhibited pronounced reductions in both total notochord length and individual cell volume after 2 hours of treatment, whereas WT fish showed only modest changes (Fig. 7G-H). These predictions closely recapitulate the experimental observations (Fig. 3, 5, 6), suggesting that Gpr133-mediated local and global mechanical feedback together buffer fluctuations in water transport, effectively maintaining the volume of each cell well-coordinated with that of its neighbors. These feedback components may also confer robustness against external perturbations.

## Discussion

Our study revealed that Ca^2+^ influx and Gpr133-dependent cAMP production synergize to control notochord vacuolated cell volume. Furthermore, our data also show that loss of Gpr133 function results in the loss of volume coordination between vacuolated cells. Theoretical modelling recapitulated the basic volume profiles and regulatory features observed in the system. Experimental and theoretical simulation results suggest that strong local negative feedback provided by tension/volume sensitive calcium channels and Gpr133-dependent cAMP are sufficient to confer volume regulation and coordination among cells.

### Vacuolated cell volume regulation shapes the AP axis

As vacuolated cells are added at the caudal end of the embryo early in development^43^ and inflate during embryo and early larval growth^12,43^, the notochord volume expands (Fig.2). Our data show that notochord volume expansion and lengthening is tightly linked to AP axis elongation (Fig.2D). As notochord volume increases during rapid growth phases, its diameter remains essentially constant, resulting in its lengthening (Fig.2F, G). This asymmetry is likely due to the physical constraints imposed by surrounding tissues including the somites and neural tube, which seems to be a conserved feature as it is also found in mice^89^. Optogenetic regulation of cAMP specifically in vacuolated cells clearly showed that notochord volume expansion drives axis elongation in the late embryos and early larva and that the loss of Gpr133-dependent regulation of notochord volume is responsible for the increase in AP length observed in *gpr133* mutants (Fig.3G-K). Strikingly, our data also revealed that the notochord volume holds AP axis length in embryos and early larvae as experimental manipulations that reduce it can shrink the AP axis in WT (Fig.3). To our knowledge, these experimentally induced dynamical changes in AP axis length, particularly shrinking, are unprecedented in vertebrates. However, circadian and activity-linked changes in height due to intervertebral disk (IVD) height fluctuations have been reported in humans^90–92^. IVD fluctuations are thought to be due to volume changes in the NP where notochord vacuolated cells reside^14,16,93–96^, suggesting that volume fluctuations in vacuolated cells are a conserved physiological feature.

### Volume control and coordination is mediated by Ca^2+^ and cAMP-dependent fluid efflux

Investigating the ion transport activities that drive volume regulation in vacuolated cells we found that *slc12a2* is required for vacuolated cell inflation and AP axis elongation (Fig.4). This activity is likely constitutively on, as suggested by the phosphorylation of Slc12 detected in NP cells, which has been linked to channel activation^67^. However, KD of *slc12a2* did not completely abolish vacuolated cell inflation, suggesting that other ion channels, likely *slc12a2* paralogues, are also involved in Na^+^/K^+^/Cl^−^ influx. Other ions such as K^+^, small molecules including amino acids, sugars, and nucleotides may also be involved in vacuolated cell inflation, as suggested by the accumulation of ATP and UTP previously reported in NP cells^13^, and the expression in vacuolated cells of various transporters including *slc38a2*, *slc7a8a*, and *slc17a9*^64,97^. However, their functional role and relative contribution remain to be investigated.

Cl^−^ efflux seems to be the main target of Gpr133-dependent cAMP regulation controlling volume dynamics in vacuolated cells. This activity is mediated by cAMP activation of Cftr and by Trpv4- and cAMP-dependent activation of Ano1 (Fig.5, 6). While Trpv4 activity is required for the rescue effect of forskolin in *gpr133* mutants via Ano1 activation^98^ (Fig.5F, L, Fig.6A, I), it is unclear which channels mediated the basal elevation of cytoplasmic Ca^2+^ observed in *gpr133* mutants (Fig.5C). It is possible that both Trpv4 and Piezo1 are activated in response to volume and membrane tension increases, respectively and that these activities provide some basal level of Ano1 activation that is independent of Gpr133. However, other channels may also regulate cytoplasmic Ca^2+^ in *gpr133* mutants and it is also possible that other ion channels and transporters contribute to volume regulation and coordination in vacuolated cells in a cAMP-dependent or independent manner as is the case of Lrrc8 (SFig.5K).

Although the volume of vacuolated cells changes along the AP axis, we observed that in WT the size distribution profile is remarkably consistent between individuals (i.e., small variance) and well-coordinated between neighbouring cells along the length of the notochord (Fig.1J, L, M, N). Our analyses suggest that volume coordination between neighbouring cells *in vivo* is mediated by Gpr133-dependent (Trpv4) (SFig.4D, E) and independent (Piezo1) (SFig.4I, J) activities. One possible explanation is that volume fluctuations leading to the loss of coordination between neighbouring cells are determined largely by cAMP-dependent volume fluctuations driven by the activities such as that of Cftr and Ano1. This may explain why volume coordination upon KD of *trpv4* is improved in the *gpr133* background (S.Fig.4E), whereas the Gpr133-independent volume coordination activity of Piezo1 may result from its intrinsic tension sensing properties^74,99–101^.

Together, genetic and pharmacological manipulation of ion channel and transporter function results suggest that during periods of larval growth constitutive activation of Slc12a2 drives volume increase mediating notochord and AP axis elongation. Then, when a certain swelling threshold is reached, Gpr133 activation may stall growth or trigger volume shrinking, dependent on the cAMP levels. The uncontrolled volume expansion and the loss of volume coordination we found in *gpr133* mutants underscore the key roles that negative feedback regulation plays in both volume control and coordination. Clearly, the cross regulation of pathways is likely more complex than the connections we have uncovered here. Future studies investigating how cAMP and Ca^2+^ regulate volume increasing and decreasing activities during windows of growth and homeostatic volume regulation will be needed to better understand how cross regulation operates *in vivo*.

### Local and long-rage coordination of volume

Modelling results suggest that local negative feedback is sufficient to provide both volume control and cell-cell coordination. While genetically encoded by the expression of various ion channels, volume coordination seems to be an emergent property of physiological cross-regulation by negative feedback at the local level. However, we also observed that longer length scales of volume coordination can emerge (Fig.1P). In our simple model, growth and stationary phases are prescribed as “global” constraints that phenomenologically define them but the origin and mechanism providing global feedback are unknown. We speculate this information may be relayed in part via long-range signals such as Ca^2+^ waves and may also involve metabolic inputs linking volume regulation and organismal growth. The nature of these links and whether mechano-sensing of the material properties of surrounding tissues, particularly at the caudal end, are involved is unclear. Also unclear is how Gpr133 may sense global mechanical inputs. However, our results and previous work^30^ suggest that Gpr133 is a mechanosensitive protein. Gpr133 requires its N-terminus and the *Stachel* sequence for swelling-induced activation. However, it is currently unclear which type of force the Gpr133 N-terminus experiences during vacuolated cell growth. This could include interaction with known or not yet defined ligands on neighbouring cells or surrounding matrix, whose relative movements in response to vacuolated cell expansion would then liberate the *Stachel* sequence to activate the receptor. This fine-tuned interaction would represent a context-adapted local response that would be superior to a global activation by an endogenous soluble ligand. Future work could investigate how supracellular volume coordination emerges and how tissue mechanics and osmoregulation are integrated by Gpr133 and other mechanisms.

The functional consequences of the loss of volume coordination may be tissue specific and related to the specific physiological function of the tissue such as electrical conduction in the heart^32^. However, one aspect that is likely common is that cell packing would be altered. In the notochord, this can cause uneven resistance to compression during vertebral bone growth and may be in part responsible for some of the observed vertebral defects in *gpr133* mutants, as shown previously for *dstyk* mutants^17^. In other contexts, such as in tumors, loss of volume coordination may cause topological defects in tissues, which has been linked to metastatic cell behaviours ^102,103^ and could possibly play a role in Gpr133-linked glioblastoma growth^26^.

Altogether, our results uncover an integrated volume control mechanism regulated by Gpr133 and reveal the existence of volume coordination between cells as an emergent property of the system.

## Acknowledgments

We thank Ryan Gray for discussions that started this study. We thank to Siyao Wang for help with HCR, Priyom Adhyapok and Bruce Rogers for statistical advice. The Duke Zebrafish Core for fish care. We would like to thank Sebastian Streichan for advice on tissue volumetry, Jorg Grandl insights into ion channels, Jorg Grandl and Huanghe Yang for critical reading of the manuscript and the members of the Bagnat, Munjal and Di Talia labs for discussions. This work was funded by National Institute of General Medical Sciences (NIGMS) grant R01GM150666 to M.B, National Institute of Neurological Disorders and Stroke grant R01NS079445 to K.R.M., and by the German Research Foundation through FOR2149 and CRC1423 (project numbers 246212759 and 421152132, respectively) to I.L. S.W. was supported by K99 award K99HD120652, N.A. received a Boehringer Ingelheim Fonds MD fellowship. P.D. was supported by the National Science Foundation Graduate Research Fellowship Program DGE-2146755. Any opinions, findings, and conclusions or recommendations expressed in this material are those of the author(s) and do not necessarily reflect the views of the National Science Foundation.

## Materials and methods

### Fish

Zebrafish, *Danio rerio*, were maintained and used in accordance with the guidelines of the Duke University Institutional Animal Care and Use Committee (IACUC). Zebrafish (*Danio rerio*) stocks were maintained at 28°C in a recirculating aquatic system. Embryos were obtained by natural spawning, with one male and one female placed together in a mating tank under controlled light–dark cycle conditions ^104^. Genotypes were determined by fin clipping. Male and female breeders between 3 - 18 months of age were used to generate experimental animals. Zebrafish larvae aged 1-6 days post-fertilization (dpf) from the Ekkwill (EK) or AB/TL genetic backgrounds were used for all experiments. Sex-based effects were not evaluated because sex determination in zebrafish occurs during the late juvenile stage, well beyond the developmental window examined in this study. Zebrafish strains generated for this study are: *TgBAC(cftr:GFP)pd1041*^105^*; Gt(Gal4FF)nksagff214a^106^; Tg(UAS:mcherry)pd1112*^13^*; Tg(col8a1a:GFP-CaaX)pd1152*^13^*; Tg(col9a2:GFP-CaaX)pd1151*^13^*; Tg(osx:mcherry-NTR)pd43*^107^; *Tg(UAS:GCaMP6f)jf46*^108^*; TgKI(cmn-tdTomato)pd1255*^109^. Zebrafish strains generated for this study include *TgKI(gpr133-mscarlet)pd1283* and *TgKI(cavin1b:hsp70l-PACmn)pd1285*.

### Genome editing

The zebrafish mutant allele *stl302* was generated by Transcription-Activator-Like-Effector-Nuclease (TALEN) technology. The TALENs were designed with the TALEN Targeter tool^52,53^ and the 5’ and 3’ TALEN arms were cloned into the backbone vectors pCS2TAL3-RR and pCS2TAL3-DD^54^, respectively, by Golden Gate TALEN assembly^52^. TALEN 1, targeting Exon 2 of *gpr133*, was composed of the left repeat variable diresidue (RVD) sequence: NI NG NG NN NG NG HD HD HD NG NG HD NI NN NN NG NG HD NN NG and the right RVD sequence: NG NG NI HD HD NG NN NN NI NG NN NG NG NG NG NN NI HD NN NN. The assembled TALEN arms in pCS2+ vector were transcribed to mRNA with the mMESSAGE mMACHINE® SP6 ULTRA kit (Ambion). A total of 30 pg combined TALEN mRNA (15 pg of left and 15 pg of right arm) was microinjected in WT AB* embryos at the one-cell stage. The injected F0 generation was raised and outcrossed to WT AB* obtaining an F1 generation to screen for stable germline-transmitted lesions. The screening was performed with 24 hpf gDNA of adult caudal fin by using the genotyping assay described below and by Sanger sequencing the PCR products that showed disruption. The PCR products were cloned into pCRII via TOPO®TA Cloning® kit (Invitrogen) and the sequencing was performed by GENEWIZ®. Zebrafish carrying interesting lesions, including the *gpr133^stl302^* allele, were intercrossed and their offspring analyzed (F2 generation).

### Genotyping

Starting from gDNA, genotyping was performed using restriction fragment length analysis. A 330 bp long region containing the TALEN-targeted enzyme site was amplified with following primers: F:5’-TCGTTTGCAATATACGACGCA-3’ and R:5’-TGCTCGAACGTTCAAATAAAAGG-3’.. The WT PCR product has an intact Tsp45I binding site and is therefore cleaved by the enzyme in two fragments of 223 bp and 107 bp. The Δ7 deletion in *gpr133^stl302^* disrupts the recognition site and induces the retention of the 330 bp product.

### Transgenic Knock-in zebrafish

For generating endogenously tagged knock-in lines, we used our strategy we previously described^110^.

#### TgKI(gpr133-mscarlet)pd1283

One-cell stage EK embryos were injected with PCR donor (20 nM), gRNA (4 µM), Cas9 protein (3 µM) (PNA Bio CP-02), and Phenol Red (0.05%). A gene fragment spanning from the middle of intron 24 to the last coding sequence codon of exon 25 of adgrd1(gpr133) was cloned into pUC19-TgKI-MCS-mScarlet-MCS-polyA (Addgene Plasmid #174023) using In-Fusion seamless cloning (Takara Bio) with the following primers: gpr133-i24-F 5’-TTCGCTAGCCCGCGGcactagcattttaacaaccgcaa-3’ and gpr133-e25-R 5’-CACCTCGAGTCTAGAtactgctgacagatctatgcgg-3’. The gRNA sites used for genomic targeting were then mutated in the donor plasmid using Q5 site-directed mutagenesis (New England Biolabs, NEB) with the following primers: gpr133-SDM-e25-gRNA2-F: 5’-atacttgggatAAAAGCACCAACTCAGCC-3’ and gpr133-SDM-e25-gRNA2-R: 5’-tcatcttcgttgGAGACATCCCGCCCTTGT-3’. The gRNA target site used for gpr133 was: gpr133-e25-gRNA2: GGCCCAAGTGTTCATCTTTG.

#### Tg(cavin1b-hsp70l:PACmn)pd1285

One-cell stage EK embryos were injected with 500 ng/μl Cas9 protein (PNA bio CP02), 50 ng/μL of gRNA and 10ng/μl of PCR donor. The donor plasmid was generated by subcloning the 2xLyn-ERex-Venus-bPAC(F198Y) sequence from pGEM-HE-2xLyn-ERex-Venus-bPAC(F198Y) (Addgene Plasmid #165489) into the donor plasmid pUC19-gbait-hsp70l-mLanYFP using In-Fusion seamless cloning (Takara Bio) with the following primers: PACmn_insert_F 5’-TTTTTCCTGACTAGTATGGGATGTATCAAATCGAAAGG-3’ and PACmn_insert_R 5’-GATCTCGAGCCGCGGCTTGTCGTTTTCCAGGGTCTG-3’. Q5 site-directed mutagenesis (New England Biolabs, NEB) was performed to add a stop codon (TAG) at the end of bPAC using the following primers: PACmn_SDM_F 5’-tagCCGCGGCTCGAGATCATT-3’ PACmn_SDM_R 5’-CTTGTCGTTTTCCAGGGTC-3’. The gRNA target site used for genomic targeting of the cavin1b promoter was: cavin1b-gRNA3 GGGTCTCATTGGAAGCCACagg.

### gRNA/Cas9 knockdown

Knockdown (KD) was done using gRNA/Cas9 injection into one-cell stage embryos as previously described ^111^. Primers used for gRNA generation and for verifying KD efficiency are compiled in S.Table 2.

### *In Situ* Hybridization Chain Reaction (HCR)

HCR probes for *gpr133*, hairpins, amplification, wash, and hybridization buffers were purchased from Molecular Instruments ^112^. HCR was performed as described previously ^113^.

### In vitro functional assays

The construct for the human GPR133 and its mutant constructs have been described previously^114^. The human N- and C-terminally tagged GPR133 were heterologously expressed in COS-7 cells grown in Dulbecco’s minimum essential medium (DMEM) supplemented with 10 % fetal bovine serum (FBS), 100 units/ml penicillin, and 100 μg/ml streptomycin at 37 °C and 5 % CO_2_ in a humidified atmosphere. For assays, cells were split into 96-well plates (1.5×10^4^ cells/well) or 12-well plates (15×10^4^ cells/well) and transfected with LipofectamineTM 2000 (Thermo Fisher Scientific, Darmstadt, Germany) according to the manufacturer’s protocol. 50 ng of receptor plasmid DNA/well were used for the transfection of 96-well plates.

For cAMP measurements under cell swelling conditions, COS-7 cells were seeded in 96-well format and transfected with the given receptor constructs. 48 hours after transfection cells were first incubated with 3-isobutylmethyl-xanthine (1 mM)-containing medium for 5 minutes and then either stimulated with DMEM-IBMX medium containing 6.4 g/l NaCl (considered as isotonic DMEM) or with DMEM-IBMX medium containing 3.5 g/l NaCl (42430, Thermo Fisher Scientific, considered as hypotonic medium with an osmolarity of 278 mOs/kg), respectively. Cells were stimulated for up to 30 min at 37 °C. After stimulation, cells were lysed in LI buffer (PerkinElmer, Rodgau, Germany) and kept frozen at −20 °C until measurement. To measure cAMP concentration, the Alpha Screen cAMP assay kit (PerkinElmer) was used according to the manufacturer’s protocol. The accumulated cAMP was measured in 384-well white OptiPlate microplates (PerkinElmer) with the EnVision Multilabel Reader (PerkinElmer).

To estimate cell surface expression of receptors carrying an N-terminal HA tag, an indirect cellular enzyme-linked immunosorbent assay (ELISA) was used as described previously^114^.

### Cell labeling and cell size measurement

Fluorescent staining solution for COS-7 cells was prepared with Hoechst (Sigma-Aldrich) and CellMask™ Deep Red (ThermoFisher Scientific) diluted at 1:2,500 and 1:1,000, respectively, in culture media. Cells were incubated with staining solution at 37 °C for 10 minutes, washed with PBS and fresh culture media was applied. Pictures were taken with CQ1 (Yokogawa Electric Corporation) and analyzed in Fiji63 using BioVoxxel plug-in (www.biovoxxel.de).

### Live imaging confocal microscopy

All live images were acquired using an inverted Leica SP8 confocal microscope using a FLUOTAR VISIR 25x/0.95 NA water immersion lens (Leica). Fish were mounted on a glass bottom dish in egg water containing 0.9% low melt agarose and egg water then covered with a mixture of egg water with 100 mg/L tricaine. Whole fish were imaged in the tiling mode and subsequently stitched in Leica LAS software. Images were then post-processed in ImageJ software.

#### Forskolin treatment imaging

For fig. 5 E-M and fig. 6 A-K larvae were anesthetized in tricaine (100mg/L) no more than 30 minutes before beginning experiment. Larvae were then sorted for fluorescence and mounted as described above. After initial plasma membrane imaging on the confocal water was removed from dish and replaced with either vehicle control (4 µl ETOH/40mL egg water) or 1 µM forskolin (Sigma-Aldrich F3917) in egg water +100 mg/L tricaine. Larvae were left for 2 hours before they were imaged again for volume and length analysis. Individual larvae were then harvested for genotyping analysis.

### Optogenetic activation

Confocal: For fig. 3G-J, larvae were mounted as described above and topped with 100 mg/L tricaine. Multiple fields of view and z-planes were acquired to capture the entire notochord volume (2.0 µm slices) with 552 nm laser line (567-754 nm). PACmn activation was performed with 488 nm laser line (493-547) at 5% laser power for all regions and z-slices along the notochord. 488 and 552 acquisitions were captured sequentially, by line, to avoid spectral bleed through as well as capture volume changes (frame rate=6.19/s). The period of activation was every 6 minutes. After activation, only the 552 nm laser to capture volume changes during recovery conditions.

Stereoscope: For figure 3K-L, larvae were mounted as previously described and topped with 100mg/L tricaine. Pacmn activation was performed by exposing the entire plate to blue light using the GFP filter at 100% on the Zeiss Axiozoom.V16. for 3.5 seconds. A brightfield image was then taken every minute for 20 minutes for standard length measurements. This was repeated 5 times. Length measurements were then completed by hand in ImageJ using the length measurement tool.

### Image analysis

For all vacuolated cell reconstructions, images were taken using a vacuolated cell specific line labelling the plasma membrane of the vacuolated cells (*col8a1a:GFPCaaX*). Images were acquired on an inverted Leica SP8 confocal microscope. All renderings and reconstructions were made using Imaris v. 9.3.1 and 9.6.0 software (Bitplane USA, Concord, MA) as described previously^8^. Notochord renderings and volume measurements were created using the *cells* feature (Imaris software, v. 9.3.1 and 9.6.0).

### 3D reconstructions

#### Pre Processing

For stitching tiled confocal acquisitions were stitched using a custom Python script(s) running in Fiji. Within each Leica .lif file, unique fish were identified by grouping consecutive tile scan series whose stage Y coordinates differed by no more than +/− 500 μm. Groupings were manually verified. After fish identification, tiles were positioned using the stage coordinates and fused with linear blending using the Grid/Collection Stitching plugin within Fiji^115^. Time Series / Concatenation for unique fish imaged at two or more discrete time points, the stitched images were concatenated sequentially per fish and drift-corrected with the Correct 3D Drift plugin^116^. For stacks differing in z-depth, the shorter stack was padded with empty (zero intensity) planes after its last z-plane to normalize image dimensions.

#### Cell rendering

Cells were segmented in 3D/4D using the Cell module in Imaris. The smallest diameter was set to 30 μm and membrane detail to 2 μm for all analyses. Intensity and quality thresholds were adjusted per fish to account for differences in signal across samples (representative values: intensity ≈ 1.25, quality ≈ 0.55). Cell renderings were compared against the raw image and manually curated within the Imaris software. Objects were deleted if they: (i) Did not match the underlying raw image, i.e., multiple cells merged into one object; (ii) Were cropped by the edge of the imaged volume or a stitching boundary; (iii) Contained segments of cell collapse. Cells incorrectly split into multiple rendered objects were merged where possible. For 4D datasets, cells were tracked within each .ims file using the Imaris tracking function; the software assigns each tracked cell a file-specific TrackID. Large time series were divided across multiple .ims files (i.e., before, during, and after treatment) due to computational and memory constraints. As TrackIDs are not shared between files, matching cells along with their associated TrackIDs were identified manually and combined in Python under a single cell identifier. For all curated rendered cells, the centroid position (x, y, z; μm) and cell volume (μm^3^) were exported from Imaris as CSV files using the Export Statistics function. 4D datasets included the time index and TrackID of each cell.

#### Post Processing

Cell centroid and AP positioning was done Using the *x* coordinate of each cell’s centroid, AP position was normalized within each fish across its curated rendered cells, running from 0 at the most anterior cell to 1 at the most posterior so that *x_i_* ∈ [0,1] in every fish. For binned analyses the normalized axis was divided into *B* equal-width bins, and cell *i* was assigned to

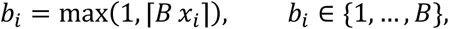

such that bin *b* covers (*b* − 1⁄*B*, *b*⁄*B*].

Two bin resolutions were used to capture different spatial scales. Because bins are equal in normalized units, their width in micron scales with the length of each fish. Binning was done by dividing the axis into 25 or 50 bins: (i) *B* = 25: each fish contributes a mean of 4.5 cells per bin (bins ∼90 μm wide at 2 DPF and ∼112 μm at 5 DPF), so a bin spans roughly a cell and its two nearest neighbors in either direction. (ii) *B* = 50: each fish contributes a mean of 2.2 cells per bin (bins ∼45 μm and ∼56 μm wide), so a bin spans roughly a cell and one adjacent neighbor.

### Notochord mesh generation and volume calculations

The outline of the notochord was segmented from the aligned volumetric data with *ilastik* and exported as pixel-by-pixel probability maps [31570887]. The probability maps were converted into triangulated surface meshes using the marching cubes algorithm to find a surface of constant probability (p = 0.25, \sigma = 10) [10.1145/37402.37422, https://doi.org/10.1242/dev.205909]. The surface meshes were smoothed with a Taubin filter (\lambda = 0.5, \mu = 0.5, 100 iterations) and visualized in Blender [https://doi.org/10.1242/dev.205909, 10.1109/ICCV.1995.466848].

The volumes, centerlines, and radii of the notochord for the different ages and conditions were extracted from the surface mesh with custom Python scripts [32939066, 32015543, 25024921, [Trimesh [Computer software]. (2019). Retrieved from https://github.com/mikedh/trimesh]. Age-volume and volume-radius dependences were determined from a linear model fit that applied a weighted least squares optimization (WLSO) to the volumes of the non-smoothed surface meshes [32015543]. The uncertainties for the WLSO were calculated from the surface area of the non-smoothed surface meshes, which assumes that the main contribution to the error comes from contraction or dilation of the notochord boundaries during the segmentation step.

### Volume coordination

Within each fish, cells were ranked by AP position, with *r_i_* the rank of cell *i*, and the neighborhood of cell *i* was defined as the cells within *k* ranks of it on either side,

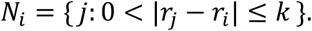

The parameter *k* sets the extent of the neighborhood. *k* = 2 was specified so |*N_i_*| = 4 except for the first few and last cells. No distance cut-off was applied, allowing every cell to be compared with the same number of neighbors regardless of local cell density or AP-specific packing. Because *N_i_* is defined by rank order rather than by position, a neighborhood can extend across bin boundaries. For each cell, the neighbor score was the mean absolute difference between its starting volume and those of its neighbors,

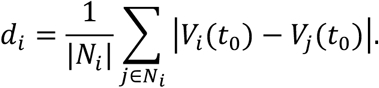

A *k* = 2 neighborhood spans a median of ∼70–90 μm along the AP axis, comparable to the width of one *B* = 25 bin. The score *d_i_* therefore reflects how a cell’s volume differs from those of the cells immediately surrounding it, providing a measure of local similarity in cell volume that we interpret as one potential indicator of coordinated growth. Two properties of the score should be noted: (i) neighbors are adjacent in AP order but not necessarily in physical contact; (ii) because *d_i_* is expressed in μm^3^, it scales with cell size. To compare groups, each fish of the comparison group (Mutant, or KD) was expressed relative to the mean of the reference group (WT, or NIC) in the same bin. The source code associated with this analysis pipeline is available on GitHub at https://github.com/brennenkos/gpr133-notochord-analysis

### Mathematical modeling and numerical simulations

We developed a mathematical model to investigate Gpr133 mediated cell volume dynamics and coordination during zebrafish notochord development. Numerical simulations were performed in MATLAB. Detailed model assumptions, governing equations, parameter values, and numerical methods are provided in Supplementary Information. The MATLAB source code and associated simulation data are available on GitHub at https://github.com/Yufei-star/Model_for_Gpr133_paper.

### Identification of phosphorylated peptides in NP cells

NP cells were harvested from IVDs of a ∼6-month-old pig as previously described ^13^. Cells were then homogenized in 50 mM ammonium bicarbonate containing 8M urea by sonication. The lysate was then cleared of debris by low g centrifugation and processed for mass spectrometry (MS). Phosphorylated peptides (S.Table1) were then isolated and identified using TiO_2_ liquid chromatography and tandem MS as previously described^117^

### Quantifications and Statistical analyses

GraphPad Prism Version 11.1.0 for Mac and Microsoft Excel were used to analyze and plot data.

## Author contributions

Conceptualization: J.B., M.B.; Methodology: J.B., J.N., K.R.M., K.L., I.L., M.B..; Validation: J.B., B.K., J.N., I.L., M.B.; Formal analysis: J.B., B.K., Y.W., N.A., A.M.R., T.S., C.W., P.D., S.W., I.L., M.B.; Investigation: J.B., J.N., N.A., C.W., T.S., A.M.R.; Software: B.K, Y.W, P.D., S.W.; Resources: K.R.M., K.L., I.L., M.B; Writing - original draft: M.B., J.B., Y.W.; Writing - review & editing: J.B., Y.W., S.W., I.L., M.B; Visualization: J.B., B.K., Y.W., A.M.R., P.D., S.W., M.B.; Supervision: M.B., I.L., S.W.; Project administration: M.B.; Funding acquisition: M.B., I.L., K.R.M., S.W.

