## Supplemental Information for "Adhesion GPCR Gpr133/Adgrd1 regulates volume control and coordination *in vivo*"

Supplemental Information includes:

Supplemental figures 1-6.

Supplementary methods.

Supplemental video 1. Video of 5 dpf WT (top) and *gpr133-/-* (bottom) larvae treated with 10 μM forskolin for 2 hours. An image was taken every 5 min for 2 hours.

Supplemental video 2. Video showing vacuolated cell volume changes before, during forskolin (fsk) treatment, and after fsk washout, as indicated by the time scale bar at the top of video. WT plots are illustrated in cyan (left) and *gpr133-/-* mutants are illustrated in magenta (right). 1 µM fsk. (top) and 5 µM fsk (bottom). The running average is displayed next to each video. Color scale bars indicate time in each condition.

Supplemental video 3—Notochord mesh in PACmn expressing larvae. Video displaying a representative notochord volume mesh of 5 dpf WT (left) and *gpr133* KD (right) larvae after PACmn activation.

Supplemental video 4— Video of repeated PACmn activation in 5 dpf WT larvae. Fish expressing *cavin1b:hsp-PACmn* are labeled as pacmn +. PACmn activation was applied in 5 repeated cycles of 3.5 second blue light followed by a brightfield imaging every minute for 20 minutes.

Supplemental table 1. Phosphorylated peptides in pig NP cells.

Supplemental table 2. List of primers used for KD and RT-PCR

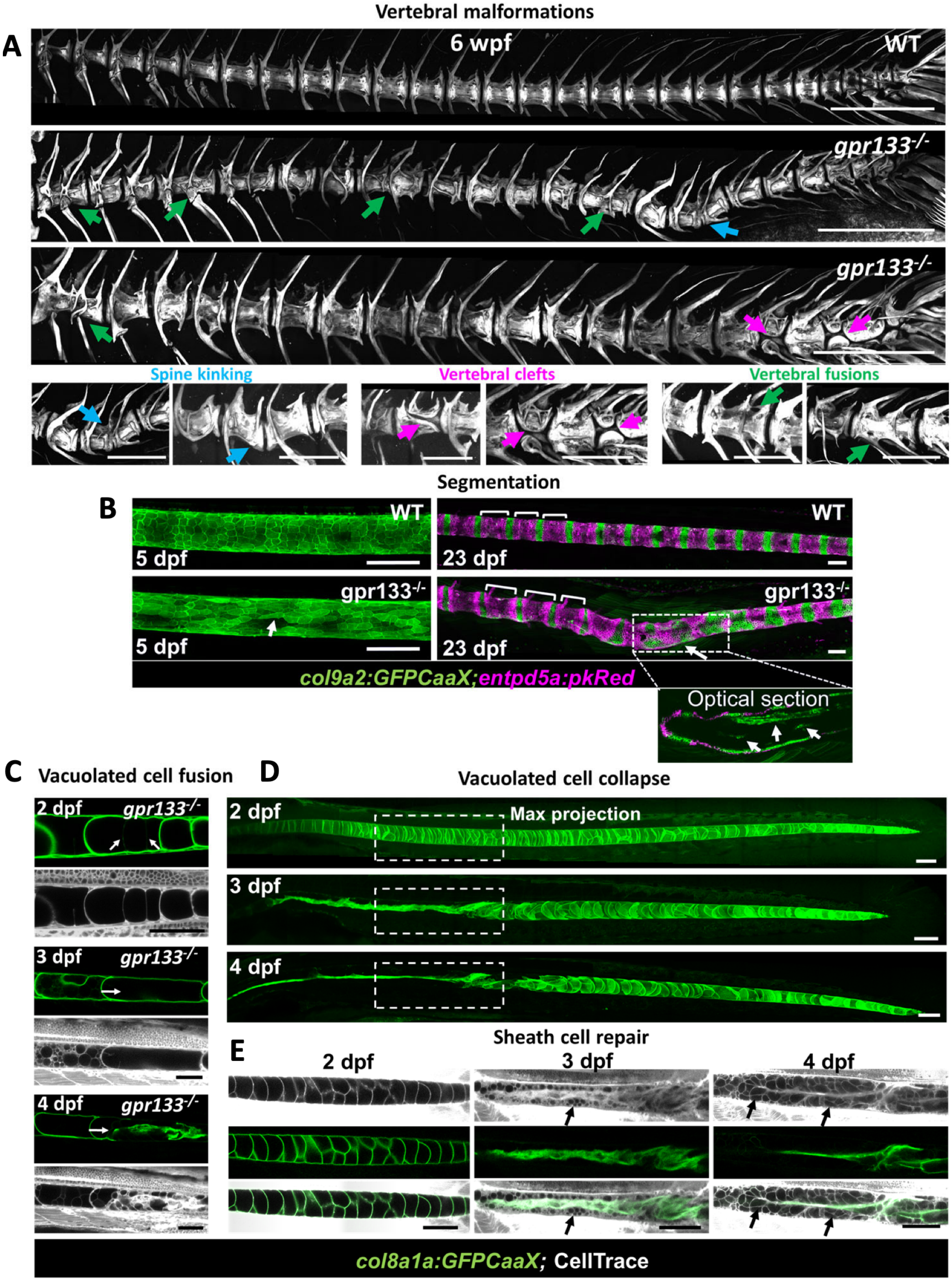


**Supplemental figure 1. Aberrant vacuolated cell fusion, and collapse leading to vertebral defects in *gpr133* mutants. A)** Maximum intensity projections of 6 weeks post fertilization (wpf) WT (top) and $gpr133^{-/-}$(bottom) vertebrae stained with alizarin red and displaying spinal defects found in $gpr133^{-/-}$. Vertebral malformations are indicated with colored arrows. Cyan points to spine kinking. Magenta points to vertebral clefts. Green points to vertebral fusions. Scale bars for entire spine images are 1 mm. Scale bars for pull outs are 500 μm. **B)** Maximum intensity projections of a 5 dpf (left) and 23 dpf (right) WT (top) and $gpr133^{-/-}$(bottom) expressing *col9a2:GFP-CaaX and entpd5a:pkRED* in the notochord sheath. Arrows indicate sheath cell stretching (left) and segmentation defects (right) at later stages in the *gpr133*$^{-/-}$. Optical section pull-out illustrates areas of sheath cell innervation and notochord defects prior to bone deposition. Brackets indicate vertebral bodies. Scale bar is 500 µm. **C)** Time-lapse series (2-4 dpf) of optical sections following vacuolated cell fusion phenotypes in *gpr133*$^{-/-}$. Fish, expressing *col8a1a:GFP-CaaX*, were stained live with CellTrace to label membranes prior to imaging. Scale bars are 100 µm. Arrows point to cells undergoing fusion. **D)** Time series (2-4 dpf) maximum intensity projections of a *gpr133*$^{-/-}$ undergoing vacuolated cell collapse. Scale bar is 100 µm. Box indicated region imaged in panel (E). **E)** Time series (2-4 dpf) of optical sections of collapsed region from fish imaged in panel D. Mutant is expressing *col8a1a:GFP-CaaX* and stained with CellTrace. Arrows point to sheath cell invasion and repair. Scale bar is 100 µm.

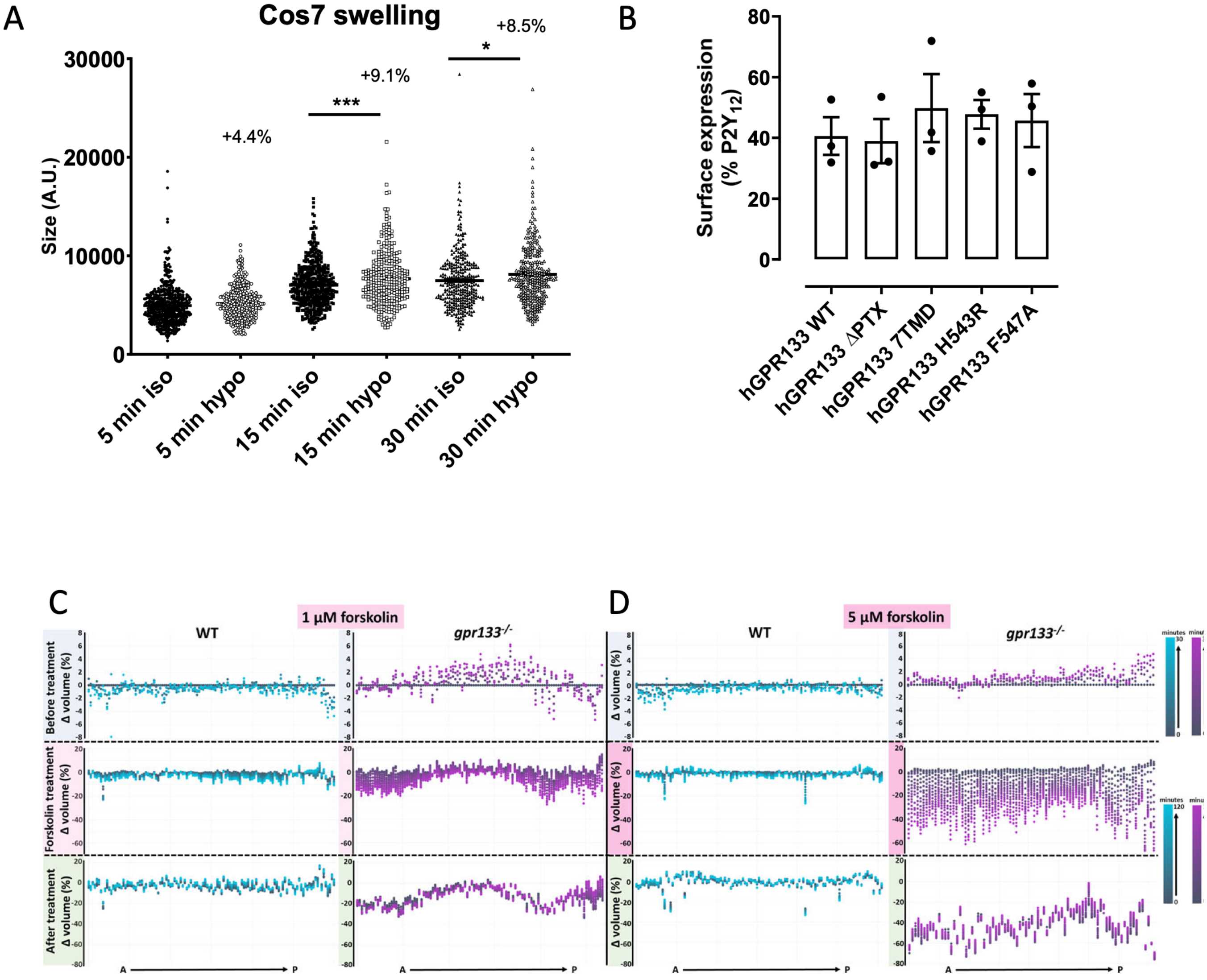


**Supplemental figure 2. A) Hypotonic swelling in COS-7 cells.** Cells were stained with CellMask Red to stain cell membranes and incubated with isotonic and hypotonic medium for 5, 15 and 30 minutes. Cell size was measured based on stains and ImageJ analysis of confocal images. (isotonic: 5 minutes: n=217, 15 minutes: n=233, 30 minute: n=188; hypotonic: 5 minutes: n=213, 15 minutes: n=169, 30 minutes n=174). **B) Surface expression of GPR133 constructs**. Surface expression of constructs tested in swelling assays were assayed by ELISA. Specific optical density (OD) readings are given as percentage of the human ADP receptor $P2Y_{12}$. **C) Forskolin treatment and washout in WT and *gpr133* mutants**. Fish were imaged using confocal microscopy while they were mounted in 0.9% low-melt agarose. Imaging was done every 6 minutes for 30 minutes before 1 µM or 5 µM forskolin was added. Fish were then imaged every 6 minutes for 2 hours after which forskolin was removed and fresh egg water was added. The recovery period was imaged every 6 minutes for 2 hours for both wt and *gpr133* mutant fish. Individual cells were then reconstructed and tracked during the entire process and their percent volume changes were plotted as volume changes in each condition. Heat maps indicate time.

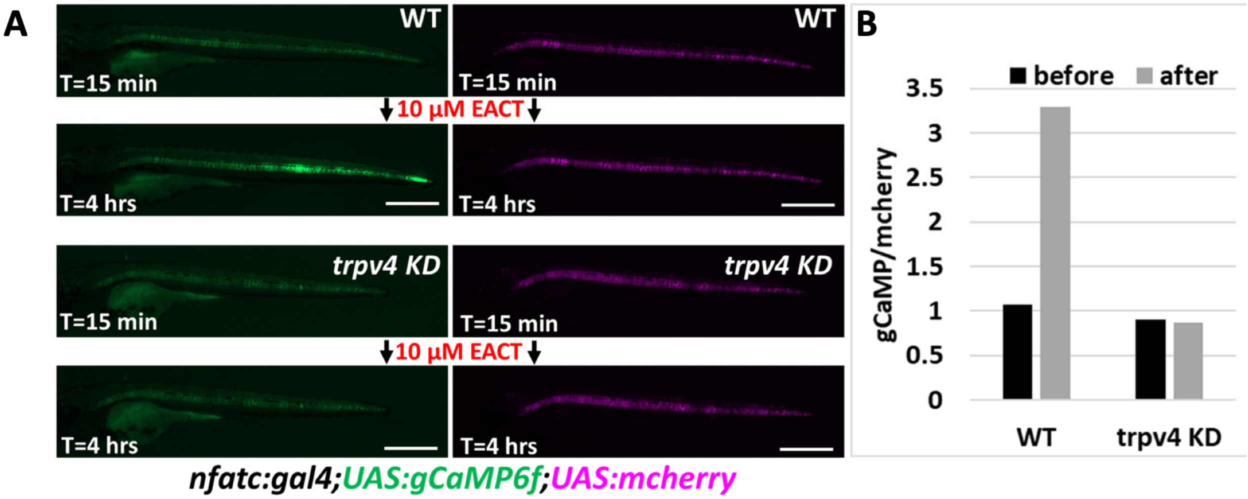


**Supplemental figure 3. EACT is a Trpv4 activator in zebrafish. A)** Whole mount images of 4 dpf larvae expressing *nfatc:gal4;UAS:GCaMP6f;UAS:mcherry* in the notochord. Timepoint 0 indicates GCaMP6f expression prior to EACT treatment (top) (n=4) followed by 4 hours of 10 µM EACT treatment (bottom). Scale bars are 500 µm. **B)** Plot displaying the integrated density ratio of GCaMP to mCherry for WT control and trpv*4* KD larvae before/after EACT treatment.

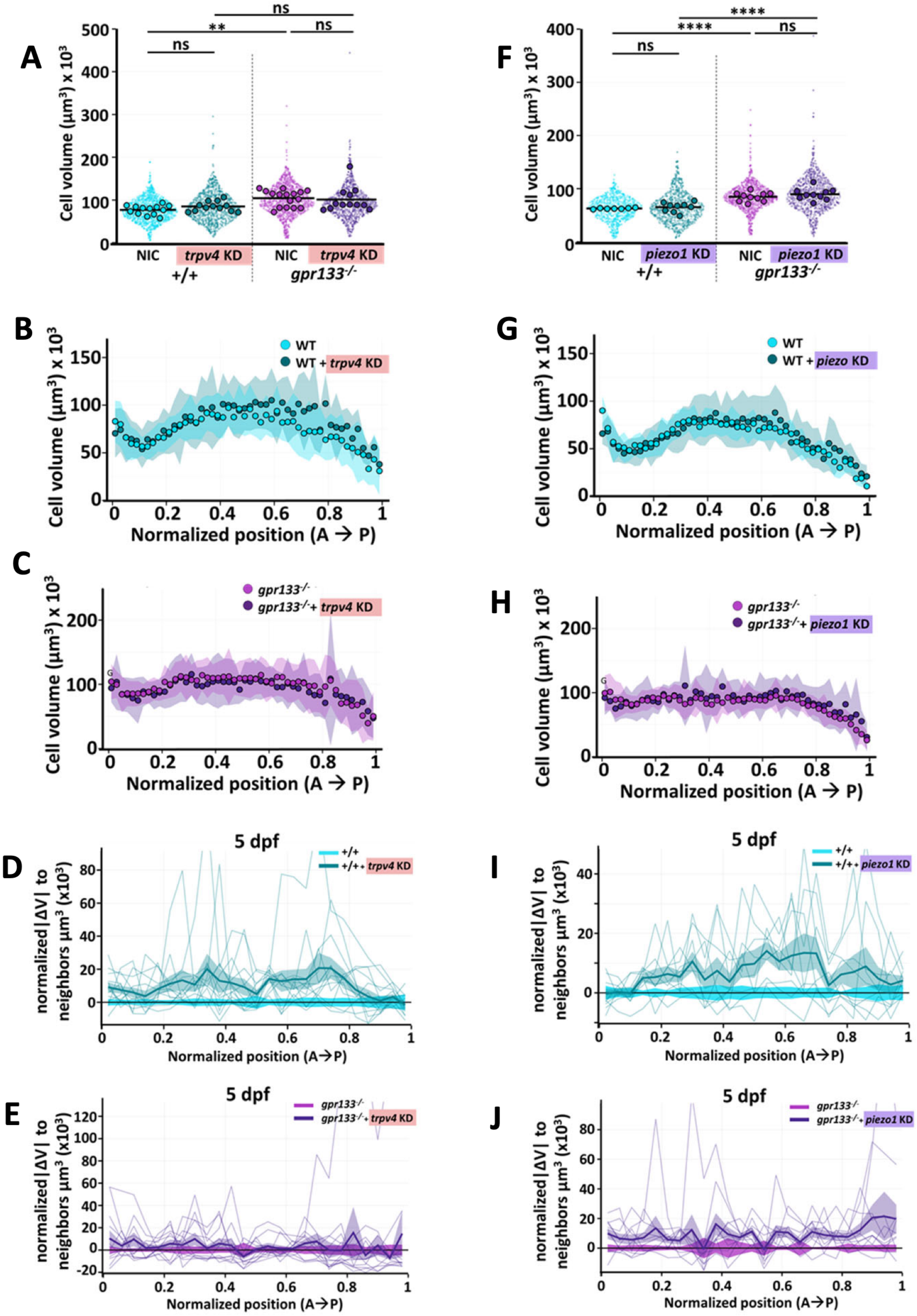


**Supplemental figure 4. Volume control and coordination upon KD of *trpv4* and *piezo1*. A)** Violin plot showing vacuolated cell volumes in 5 dpf for WT and *gpr133-/-* larvae with or without *trpv4* KD. n= 13, 12, 16, 12, respectively. **$p=0.0011$, 2-way ANOVA with Holm adjusted pairwise t-test. Larger points indicate average volume per fish. **B)** Plot of vacuolated cell volumes along the AP axis of 5 dpf WT with and without *trpv4* KD. Shading indicates standard deviation from the mean. n= 13, 12, respectively. Larger points indicate average volume per fish. **C)** Plot of vacuolated cell volumes along the AP axis in *gpr133-/-* with and without *trpv4* KD. Shading indicates standard deviation from the mean. n=16, 12, respectively. **D)** Plot of volume coordination (|DV|) along the AP axis 5 dpf WT with and without *trpv4*

KD, normalized to WT. Shaded regions represent standard error from the mean and lines represent individual fish. n=13, 12, respectively. **$p=0.0033$. **E)** Plot of volume coordination (|DV|) along the AP axis of 5 dpf gpr*133-/-* with and without *trpv4* KD, NIC *gpr133-/-*. Shaded regions represent standard error from the mean and lines represent individual fish. n=16, 12, respectively. **F)** Violin plot of vacuolated cell volumes of 5 dpf WT and *gpr133-/-* with or without *piezo1* KD. n=7, 9, 10, 10, respectively ****$p<0.0001$, 2way ANOVA with Holm adjusted pairwise t-tests. **G)** Plot illustrating vacuolated cell volumes along the AP axis in WT +/- *piezo1* KD. Shading indicated standard deviation from the mean. n=7, 9, respectively. **H)** Plot of vacuolated cell volumes along the AP axis of *gpr133-/-* with or without *piezo1* KD. Shading indicates standard deviated from the mean. n= 10, 10, respectively. **I)** Plot of volume coordination (|DV|) along the AP axis of 5 dpf WT with and without *piezo1* KD, normalized to WT. Shaded regions represent standard error and lines represent individual fish. n=7, 9, respectively. *$p=0.017$. Welch’s t-test**.** **J)** Plot of volume coordination (|DV|) along the AP axis of 5 dpf *gpr133-/-* with and without *piezo1* KD, normalized to NIC *gpr133-/-.* Shaded regions represent standard error and lines represent individual fish. n=10,10, respectively. **$p=0.0025$, Welch’s t-test.

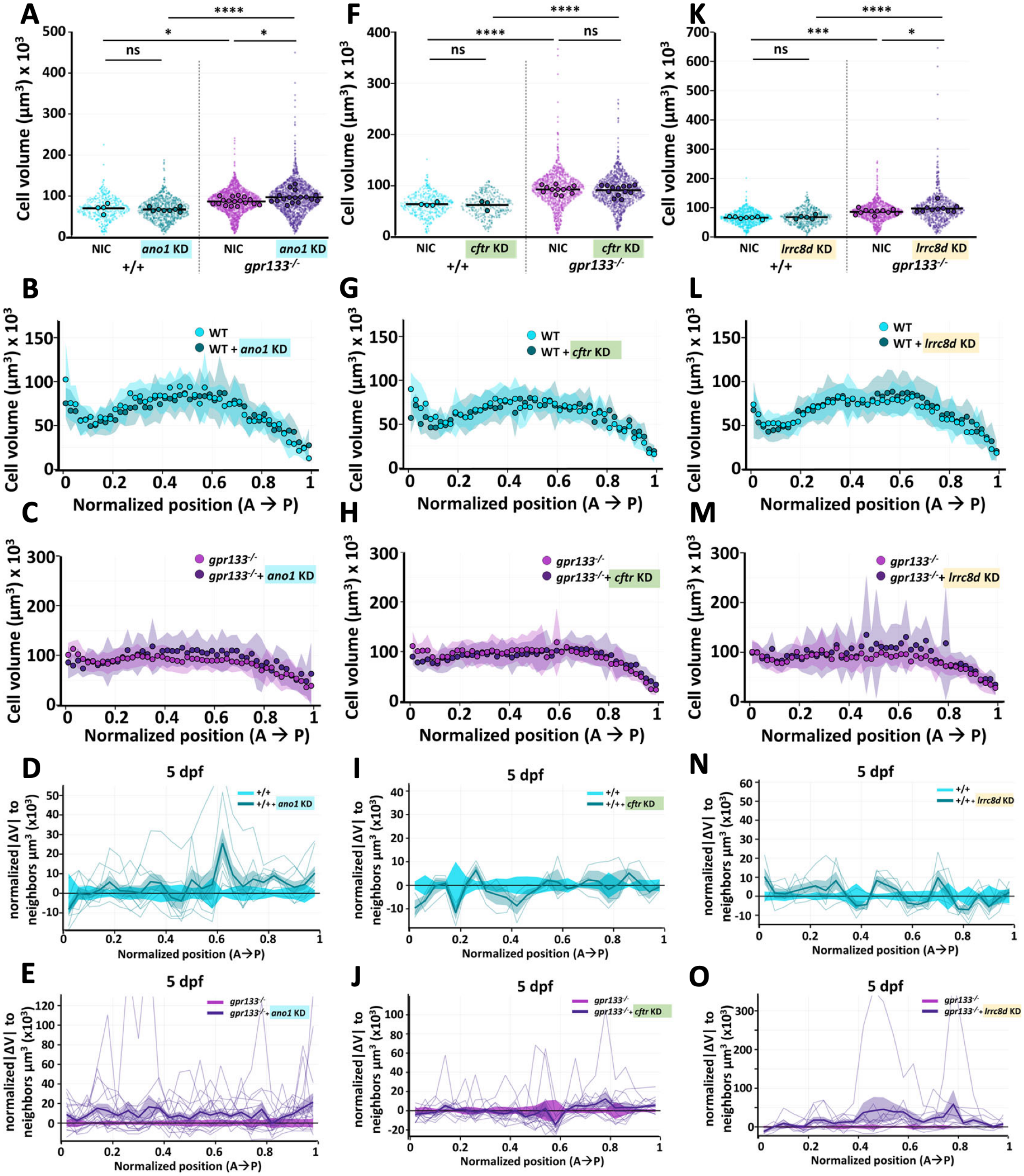



**Supplemental figure 5**. **Volume control and coordination upon KD of *ano1, cftr,* and *lrrc8d***. **A)** Violin plot of vacuolated cell volumes in 5 dpf for WT and *gpr133-/-* with or without *ano1* KD. n= 4, 8, 17, 17, respectively. * p=0.023 ****<0.0001, 2-way ANOVA with Holm adjusted pairwise t-test. Larger points indicate average volume per fish. **B)** Plot illustrating vacuolated cell volumes along the anterior-posterior axis between WT +/- *ano1* KD. Shading indicates standard deviation from the mean. n=4, 8, respectively. Larger points indicate average volume per fish. **C)** Plot of vacuolated cell volumes along the AP axis between in *gpr133*$^{-/-}$ and *gpr133-/-* with *ano1* KD. Shading indicated standard deviation. n=17, 17, respectively. Larger points indicate average volume per fish. **D)** Plot of volume coordination (|DV|) along the AP axis of 5 dpf WT with and without *ano1* KD, normalized to WT NIC. Shaded regions represent standard error and lines represent individual fish. n=4,8, respectively. **E)** Plot of volume coordination (|DV|) along the AP axis of 5 dpf *gpr133-/-* with and without *ano11* KD, normalized to NIC *gpr133-/-.* Shaded regions represent standard error and lines represent individual fish. n=17, 17, respectively. **$p$=0.0023. **F)** Violin plot showing vacuolated cell volumes in 5 dpf WT and *gpr133-/-* with or without *cftr* KD. ****$p<0.0001$. n=4, 3, 12, 13, respectively.

**G)** Plot illustrating vacuolated cell volumes along the anterior-posterior axis of WT +/- *cftr* KD. Shading indicated standard deviation. n=4, 3, respectively. **H)** Plot of vacuolated cell volumes along the AP axis of *gpr133-/-* with or without *cftr* KD. Shading indicated standard deviation. n=12, 13, respectively. **I)** Plot of volume coordination (|DV|) along the AP axis of 5 dpf WT with and without *cftr* KD, normalized to WT NIC. Shaded regions represent standard error and lines represent individual fish. WT n=4, 3, respectively. **J)** Plot of volume coordination (|DV|) along the AP axis of 5 dpf *gpr133-/-* with and without *cftr* KD, normalized to NIC *gpr133-/-.* Shaded regions represent standard error and lines represent individual fish. n=12, 13, respectively. **K)** Violin plot of vacuolated cell volumes at 5 dpf for WT and *gpr133-/-* with and without *lrrc8d* KD. ***$p=0.00061$. *$p=0.027$. ****$p<0.0001$ n=7, 5, 11, 10, respectively. **L)** Plot illustrating vacuolated cell volumes along the anterior-posterior axis between WT +/- *lrrc8d* KD. Shading indicated standard deviation. n=7, 5, respectively. **M)** Plot of vacuolated cell volumes along the anterior-posterior axis of 5dpf *gpr133-/-* with and without *lrrc8d* KD. Shading indicated standard deviation. n=11, 10, respectively. **N)** Plot of volume coordination (|DV|) along the AP axis of 5 dpf WT with and without *lrrc8d* KD, normalized to WT NIC. Shaded regions represent standard error and lines represent individual fish. n=7, 5, respectively. **O)** Plot of volume coordination (|DV|) along the AP axis of 5 dpf *gpr133-/-* with and without *lrrc8d* KD, normalized to NIC *gpr133-/-.* Shaded regions represent standard error and lines represent individual fish. n=11, 10, respectively. *$p=0.010$, Welch’s t-test.

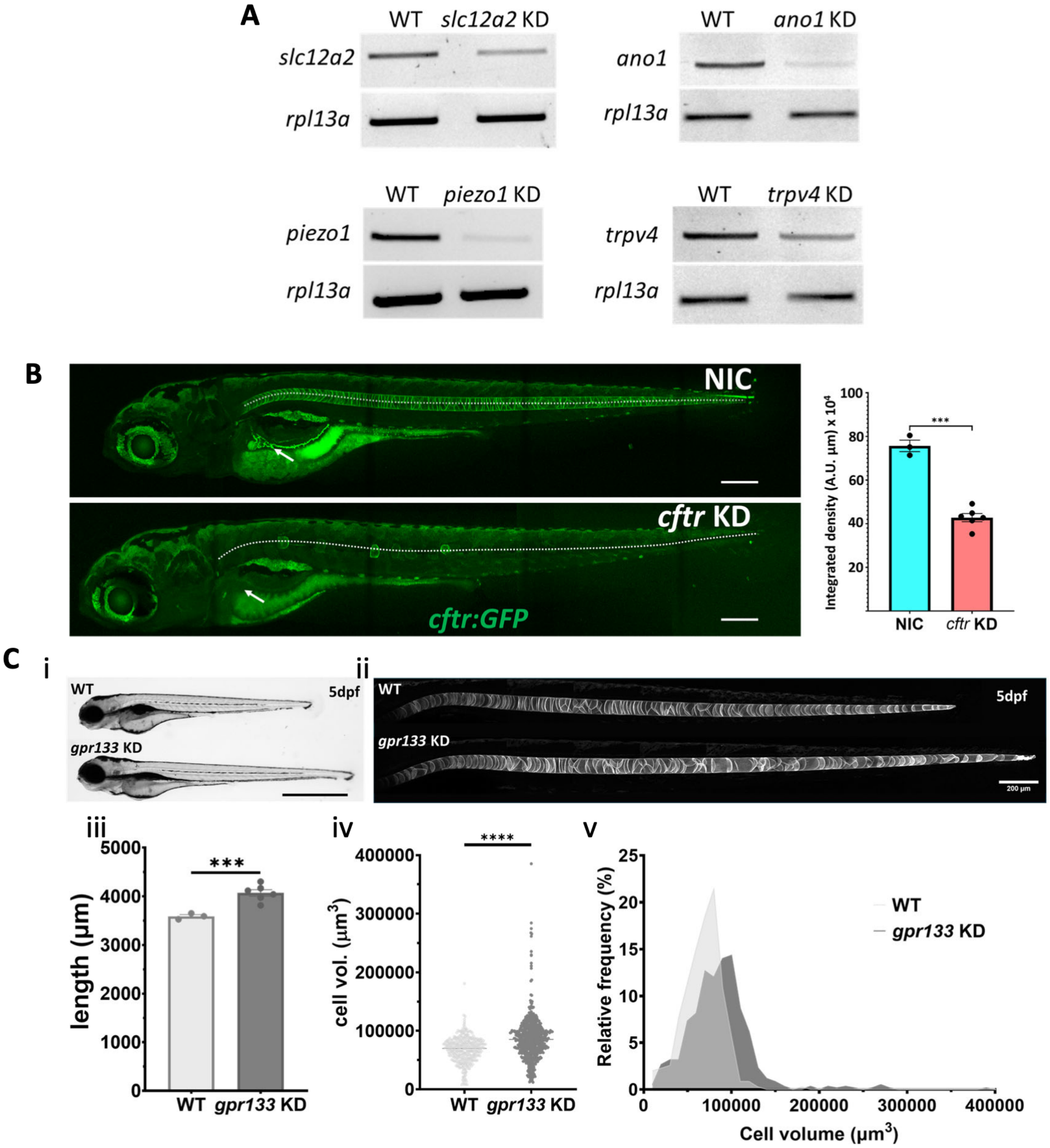


**Supplemental figure 6**. **Validation of KD. A)** DNA gel electrophoresis of RT-PCR of *piezo1*, *slc12a2*, *ano1*, *trpv4* KD compared to WT. *rpl13a* was used as the housekeeping gene for all reactions. **B)** Confocal images of 5 dpf *TgBAC*(*cftr:GFP*) NIC (top) and *cftr* KD (bottom) larvae. Graph (right) displays the decrease in integrated density of Cftr-

GFP expression in KD animals. Dashed white line represents where integrated density measurement was conducted along the axis. n=3,6, respectively. Error bars represent standard error. *** p=0.0005, Welch’s t-test. Scale bar=100µm. **C) Ci)** Brightfield images of 5 dpf NIC (top) and *gpr133* KD larvae. Scale bar =1mm. **Cii)** Maximum intensity projection confocal images of 5 dpf NIC (top) and *gpr133* KD (bottom) larvae expressing *col8a1a:GFP-CaaX* in the notochord. Scale bar=200 µm. **Ciii)** Graph of standard length of NIC and *gpr133* KD larvae at 5 dpf. ***p=0.0005, Welch’s t-test n=3, 6, respectively. **Civ)** Violin plot showing the vacuolated cell volumes between WT and *gpr133* KD larvae. ****p<0.0001, n=3,6, respectively. **Cv)** Plot of cell volume distributions for NIC and *gpr133* KD.

### Supplementary Methods: A Biophysical Model of Gpr133 Mediated Notochord Cell Volume Dynamics and Coordination

#### 1. MODEL DESCRIPTION

We model the zebrafish notochord as a one-dimensional array of $N$ vacuolated cells, each represented as a cylindrical compartment of fixed radius $R$ and variable length $L_i(t)$. The corresponding cell volume and membrane surface area exposed to the extracellular fluid are:

$$V_i = \pi R^2 L_i, S_i = 2\pi R L_i. \qquad (1)$$

The volume of each cell evolves through transmembrane water transport. Specifically, the cell volume satisfies:

$$\frac{dV_i}{dt} = -J_{w,i} S_i, \qquad (2)$$

where $J_{w,i}$ denotes the net water efflux per unit membrane area. The negative sign indicates that positive water efflux decreases cell volume.

##### Water Flux Model

The net water efflux is decomposed into four contributions,

$$J_{w,i} = \underbrace{-J_w^{(b)}}_{\text{basal flux}} + \underbrace{\gamma T_i J_w^{(0)}}_{\text{cell-autonomous tension feedback}} + \underbrace{\lambda_G (L_{\text{tot}} - L_{\text{tar}})}_{\text{global volume control}} + \underbrace{\sigma_\eta \xi_i(t)}_{\text{noise}}, \qquad (3)$$

where $J_w^{(b)}$ is the basal water influx generated by active ion transport, $J_w^{(0)}$ is the characteristic water flux scale associated with mechanical feedback, $T_i$ is the membrane tension of cell $i$, $\gamma$ quantifies the strength of cell-autonomous tension feedback, representing mechanosensitive regulation mediated by Gpr133 and $Ca^{2+}$ channels, and $\lambda_G$ is the gain of the global volume regulation. Here, $L_{tot} = \sum_i^N L_i$ is the total tissue length, and $L_{tar}$ is dynamically evolving target length that defines the global volume-control feedback. The term $\xi_i(t)$ denotes Gaussian white noise with amplitude $\sigma_\eta$.

##### Local Mechanical Feedback

Membrane tension is modeled as a linear elastic response to deviations from a reference membrane area,

$$T_i = k \left( S_i - S_i^{(0)} \right), \qquad (4)$$

where $S_i^{(0)}$ is the reference (zero tension) membrane surface area and $k$ is an effective membrane elastic modulus. To allow tension relaxation over longer timescales, the reference membrane area is itself adaptive and evolves according to

$$\frac{dS_i^{(0)}}{dt} = \alpha_{S0}\left(S_i - S_i^{(0)}\right), \qquad (5)$$

where $\alpha_{S0}$ is the relaxation rate. Consequently, an increase in cell size initially elevates membrane tension, which enhances water efflux, while the gradual adaptation of the reference area relaxes the tension. The local feedback term in Eq. (3), $\gamma T_i J_w^{(0)}$, represents mechanosensitive regulation of water transport. Biologically, this feedback is hypothesized to arise from tension sensing mediated by Gpr133 and $Ca^{2+}$ dependent signaling pathways. We assume that increased membrane tension activates these mechanosensitive pathways, leading to chloride efflux through chloride channels (e.g., Ano1), which in turn drives osmotically coupled water efflux and consequently reduces cell volume.

#### Global Volume Control

The total notochord length is defined as

$$L_{\text{tot}} = \sum_{i=1}^{N} L_i.$$

To regulate tissue growth, all cells experience shared feedback proportional to the difference between the current tissue length and a prescribed target length $L_{\text{tar}}$,

$$\lambda_G (L_{\text{tot}} - L_{\text{tar}}).$$

The target length evolves according to

$$\frac{dL_{\text{tar}}}{dt} = g_{\text{tar}}(t, L_{\text{tar}}), \qquad (6)$$

where in this study,

$$g_{\text{tar}} = \frac{L_\infty - L_{\text{tar}}}{\tau_{\text{grow}}},$$

such that the target length asymptotically approaches the steady state value $L_\infty$ with characteristic timescale $\tau_{\text{grow}}$. The global feedback serves two complementary functions. During development, the increasing target length promotes tissue growth by reducing the effective water efflux from all cells. As the tissue approaches its target size, the same feedback suppresses further expansion, representing the effective mechanical confinement arising from cell-cell contact within the notochord. Biologically, we hypothesize that this tissue level feedback is mediated by Gpr133, which senses the global mechanical state of the tissue and regulates water transport accordingly.

#### Final Governing Equations

Substituting Eqs. (1)–(6) into the volume balance yields the governing equations for the evolution of individual cell lengths,

$$\frac{dL_i}{dt} = -\frac{2}{R} L_i \left[ -J_w^{(b)} + a(L_i - L_i^{(0)}) + \lambda_G \left( \sum_{i=1}^{N} L_i - L_{\text{tar}} \right) + \sigma_\eta \xi_i \right], \qquad (7)$$

together with the evolution equations for the reference cell length,

$$\frac{dL_i^{(0)}}{dt} = \alpha_{S0} \left( L_i - L_i^{(0)} \right), \qquad (8)$$

and the target tissue length,

$$\frac{dL_{\text{tar}}}{dt} = \frac{L_\infty - L_{\text{tar}}}{\tau_{\text{grow}}}. \qquad (9)$$

Here,

$$L_i^{(0)} = \frac{S_i^{(0)}}{2\pi R}$$

is the reference length corresponding to the zero-tension membrane area, and

$$a = 2\pi\gamma k R J_w^{(0)}$$

is an effective coefficient that combines the strength of mechanical feedback, membrane elasticity, and the characteristic water flux scale. The parameter values used in all simulations are summarized in **Table S1**.

#### 2. SIMULATION SETUP

##### Drug Perturbation (Forskolin)

To investigate the response of notochord cell volume dynamics to acute forskolin treatment, we performed simulations in two consecutive stages: pre-treatment growth and drug perturbation. In the first stage, the notochord was allowed to grow from 2 to 5 days post-fertilization (dpf), corresponding to 72 hours of development. During this period, the target notochord length evolved according to the prescribed growth law,

$$\frac{dL_{\text{tar}}}{dt} = \frac{L_\infty - L_{\text{tar}}}{\tau_{\text{grow}}},$$

where $L_\infty = 4500\,\mu\text{m}$ and $\tau_{\text{grow}} = 72\,\text{h}$. The final state at 5 dpf was then used as the initial condition for the subsequent treatment simulations.

To represent the distinct mechanical regulatory mechanisms in wild-type and *gpr133* mutant tissues, we considered two representative parameter regimes:

- *gpr133* mutant: Weak local mechanical feedback ($\gamma = 0.025\,\mu\text{m/nN}$), representing residual $Ca^{2+}$-dependent mechanosensitive signaling, with no global volume regulation ($\lambda_G = 0$).
- Wild type: Strong cell-autonomous mechanical feedback ($\gamma = 6.25\,\mu\text{m/nN}$) together with tissue-level global volume regulation ($\lambda_G = 0.0333\,\text{h}^{-1}$).

In the second stage, control and forskolin treatment simulations were performed for 2 hours, starting from the same pre-treatment state for each realization. During treatment, the target notochord length was held constant, while both local and global mechanical feedback mechanisms remained active with their original parameter values.

Forskolin elevates intracellular cAMP levels, thereby enhancing ion transport and promoting osmotically driven water efflux. In the model, this effect was represented by decreasing the basal water influx parameter $J_w^{(b)}$ from $0.167\,\mu\mathrm{m/h}$ to $-1.167\,\mu\mathrm{m/h}$, corresponding to an additional outward water flux of $1.333\,\mu\mathrm{m/h}$. The same perturbation was applied to both wild-type and *gpr133* mutant simulations, while all other model parameters remained unchanged. In control simulations, the basal water influx was maintained at its original value.

For each genotype, 30 independent simulation realizations were performed. The percentage change in total notochord length was calculated as

$$\frac{\Delta L_{\text{tot}}}{L_{\text{tot}}} = \frac{L_{\text{tot}}^{\text{after}} - L_{\text{tot}}^{\text{before}}}{L_{\text{tot}}^{\text{before}}} \times 100\%,$$

where $L_{\text{tot}}^{\text{before}}$ and $L_{\text{tot}}^{\text{after}}$ denote the total notochord lengths before and after treatment, respectively. Similarly, the percentage change in individual cell volume was calculated as

$$\frac{\Delta V_i}{V_i} = \frac{V_i^{\text{after}} - V_i^{\text{before}}}{V_i^{\text{before}}} \times 100\%.$$

The distributions of total notochord length changes were obtained from the 30 independent realizations, whereas individual cell volume changes were pooled across all cells and simulation realizations. These results were used to characterize the differential responses of wild-type and *gpr133* mutant tissues to forskolin treatment (Fig. 7G, H).

**Table S1.** Model parameters and reference values

| Parameter | Symbol | Dimensional value | Unit |
| --- | --- | --- | --- |
| Number of cells | $N$ | 120 | – |
| Cell radius | $R$ | 25 | $\mu$m |
| Basal water influx | $J_w^{(b)}$ | 0.167 | $\mu\mathrm{m\ h}^{-1}$ |
| Local tension-feedback coupling strength | $\gamma$ | 6.25 | $\mu$m/nN |
| Global volume regulation gain | $\lambda_G$ | 0.0333 | $\mathrm{h}^{-1}$ |
| Tension coefficient | $k$ | 0.025 | $\mathrm{nN}/\mu\mathrm{m}^3$ |
| Noise amplitude | $\sigma_\eta$ | 0.50 | $\mu\mathrm{m\ h}^{-1}$ |
| Reference area relaxation rate | $\alpha_{S_0}$ | 0.00833 | $\mathrm{h}^{-1}$ |
| Growth timescale | $\tau_{\text{grow}}$ | 72 | h |
| Steady state target length | $L_\infty$ | 4500 | $\mu$m |
